# Siglecs in the Porcine Oviduct and Sialylated Ligands on Sperm: Roles in the Formation of an Immune-Quiescent Sperm Reservoir

**DOI:** 10.64898/2026.12.14.773957

**Authors:** Leonardo M. Molina, Hao-Chun Fan, Lauren E. Pepi, Asif Shajahan, Kankanit Doungkamchan, Parastoo Azadi, Daniel B. McKim, Adrienne M. Antonson, David J. Miller

## Abstract

Following insemination, seminal fluid and sperm trigger a uterine immune response that facilitates sperm clearance. Conversely, sperm transit and storage within the oviduct activate greatly reduced phagocytic or inflammatory responses in the absence of disease. The oviduct thus maintains a distinct immunological microenvironment that fosters sperm survival while preserving the capacity to mount a defense against pathogens, although the mechanisms underlying this sperm-selective immune response remain poorly understood. This study investigates whether sialylated glycoconjugates on the porcine sperm glycocalyx modulate oviductal immunity through interactions with sialic acid-binding immunoglobulin-type lectins (Siglecs). We identified eight Siglecs expressed in the lower oviduct, including five possessing immunoreceptor tyrosine-based inhibitory motifs (Siglecs-2, -3, -5, -10, and -11). Mass spectrometry and lectin profiling revealed that sperm possess α2,3- and α2,6-linked sialic acids, with α2,3-linked sialic acids predominating, localized primarily to the acrosomal region of the sperm head. Using primary three-dimensional oviduct epithelial cell spheroids that recapitulate oviduct physiology *in vitro*, we evaluated whether sperm surface sialic acid content modulated the immune response of oviduct cells. While native sperm sialoglycans maintained relative immune quiescence, both hypo- and hyper-sialylation of the sperm surface disrupted this homeostatic balance, triggering an inflammatory response characterized by the upregulation of *IL1B*, *CXCL8*, and *TNF*. These findings indicate that the oviductal immune microenvironment is highly sensitive to the composition of the sperm glycocalyx, highlighting a model in which sperm sialoglycan-oviductal Siglec axis functions as an immune-regulatory checkpoint during sperm reservoir formation.

**Significance Statement:** The identification of inhibitory Siglecs in the oviduct sperm reservoir, together with the immune consequences of modifying sperm surface sialic acid carbohydrates to perturb sperm binding to Siglecs, supports a mechanism of sperm-mediated immune regulation within the female reproductive tract. By demonstrating that alterations in sperm surface sialylation modulate oviductal cytokine gene expression, this work clarifies how allogenic gametes survive during prolonged storage in the oviduct. Our findings support the existence of a sperm sialoglycan-oviductal Siglec axis that shapes the oviduct’s unique immunophysiology, establishing a glycan-dependent immune checkpoint that facilitates successful reproduction in mammals.

## Introduction

Sperm transport to the site of fertilization relies on complex interactions between sperm and the female reproductive tract. In mammals, only a small subpopulation of ejaculated or deposited sperm successfully traverses the uterus to reach the site of fertilization in the upper oviduct (1). In mammals such as pigs, most sperm are lost due to uterine backflow following insemination (2). Further clearance is mediated by innate immunity: interactions of sperm, seminal plasma, and semen extenders with the uterine milieu trigger an immediate inflammatory response, characterized by the release of pro-inflammatory cytokines and chemokines (3), which recruit polymorphonuclear neutrophils (PMNs) and other leukocytes into the uterine lumen, facilitating rapid sperm clearance (3–6).

Conversely, sperm that reach the oviduct adhere to the epithelial lining of the isthmus, forming the oviductal sperm reservoir. Reservoir binding suppresses intracellular Ca^2+^ elevation and reduces sperm motility, allowing sperm to remain viable for extended periods before being gradually released and moving to the ampulla for fertilization (7–10). This process extends the fertilization window and helps prevent polyspermy (11–13). Sperm adhesion to the oviduct epithelium is mediated, in part, by carbohydrate-dependent interactions between oviduct glycans and sperm surface receptors (14). In pigs, sperm preferentially bind to two oviduct glycan motifs, 6-sialylated multi-antennary oligosaccharides and 3-O-sulfated Lewis X trisaccharides which, similar to what is observed in vivo, also help promote sperm viability by modulating intracellular Ca^2+^ influx and oxidative phosphorylation (15–18).

While the mechanical and molecular basis of sperm binding to the oviduct epithelium has been partially elucidated, the immunological mechanisms that permit prolonged sperm survival within this environment remain poorly understood. Notably, the porcine oviduct contains limited PMNs and macrophages, particularly within the isthmus, regardless of the stage of estrus (19). In contrast to the uterus, sperm entry into the oviduct does not result in a robust recruitment of phagocytic immune cells (20). The oviduct must support both allogenic spermatozoa and the semi-allogenic embryo during transit and reservoir storage without mounting an immune attack, while still retaining the capacity to respond to dysfunction or disease.

Accumulating evidence suggests that sperm-oviduct interactions actively promote a localized immunosuppressive microenvironment (21–23). For example, human *in vitro* models demonstrate that contact between sperm and oviduct epithelial cells drives a downregulation of diverse pro-inflammatory mediators, including critical interleukins and leukocyte-recruiting chemokines (21). At the same time, this cellular crosstalk stimulates potent anti-inflammatory signals, including IL10, TGFβ1, BMP4, and PGE_2_ (21–23), diminishing local immune cell recruitment and preventing sperm from being targeted by the female immune system.

Because cell surface glycans are key modulators of innate immunity, attention has increasingly been given to the role of sialic acids, a family of nine-carbon sugars commonly found at the termini of glycans that are abundant on mammalian cell surfaces (24). Sperm from multiple species possess a dense glycocalyx enriched in sialoglycans (25, 26). The sperm sialome is dynamically remodeled during epididymal maturation, ejaculation, transit through the female tract, and capacitation (27, 28). Notably, alterations in the sperm sialome can influence immune clearance. For instance, mouse epididymal sperm with enzymatically reduced sialic acid content experienced higher rates of phagocytosis by uterine macrophages (27). Interestingly, sperm with excessive sialylation following exposure to accessory gland fluids also underwent higher rates of phagocytosis when compared to control epididymal sperm (27). These findings suggest that sperm survival depends on maintaining an optimal or homeostatic level of surface sialylation and that the female reproductive tract can detect subtle changes in sperm glycan composition.

Sialylated glycans interact with several receptors, of which Siglecs are the most abundant and functionally significant (29). Siglecs, members of the immunoglobulin superfamily, mediate self-recognition and help distinguish “self” from “non-self” through interactions with host sialoglycans. Although Siglec signaling has been primarily studied in the context of cancer, where tumor cells exploit Siglec pathways to dampen the immune response, the same mechanisms are critical for immune homeostasis under healthy conditions (29). Siglecs are broadly expressed on cells from the innate and adaptive immune systems, where they regulate cellular immune activation and suppression. Siglecs are also found on non-immune cells and tissues (30). Moreover, Siglecs have been recently identified in the endometrium (31) and cervical epithelium (32), suggesting potential roles in reproductive immunity.

It has been proposed that sperm interact with uterine Siglecs as they traverse the reproductive tract and that Siglec-mediated signaling could help sperm survive the severe inflammatory response that occurs in the endometrium following insemination (31). Notably, mouse and human sperm bind to certain recombinant Siglec proteins *in vitro* (27, 31). However, there is currently no direct evidence of Siglec involvement in sperm immune evasion or sperm-induced immune suppression through Siglec signaling.

While these insights collectively support the potential for Siglecs to mediate immune signaling in response to “non-self” sperm and pathogens within the female reproductive tract, their expression and function in the oviduct, particularly in response to sperm, remain unexplored. We hypothesized that oviductal Siglecs recognize sperm sialoglycans, thereby suppressing local immune activation and facilitating sperm reservoir formation. Through glycomic analyses and functional studies using an *in vitro* oviduct spheroid system, we show that sperm sialylation status influences epithelial immune signaling. These results uncover a potential mechanism by which sperm-Siglec interactions contribute to the immune-quiescent environment required for prolonged sperm survival in the oviduct.

## Results

### Siglecs in the Porcine Oviduct Epithelium

To evaluate the presence of Siglecs in the reproductive tract, total RNA was collected from the uterus, isthmus, and ampulla of non-cycling prepubertal gilts and gilts in the late follicular stage of estrus. Analysis by RT-qPCR revealed transcripts for eight Siglecs (Siglecs-1, -2, -3, -5, -10, -11, -14, and -15) in all three tissues examined (**Fig. 1**). Of these, five contain immune-inhibitory motifs (Siglecs-2, -3, -5, -10, and -11), two contain immune-activating motifs (Siglecs-14 and -15), and Siglec-1 lacks any known immunoregulatory motifs (33). Expression of most Siglecs decreased during the late follicular stage. In the uterus, all Siglecs except Siglec-10 were expressed at lower level in late follicular gilts than in non-cycling prepubertal gilts (**Fig. 1**). Similar reductions were observed in the oviduct, including Siglecs-2, -3, -5, -11, and -15 in the isthmus and Siglecs-3 and -5 in the ampulla (**Fig. 1**). Notably, across all three tissues, no Siglec exhibited higher expression in the late follicular phase when compared to prepubertal gilts (**Fig. 1**).

**Figure 1.**
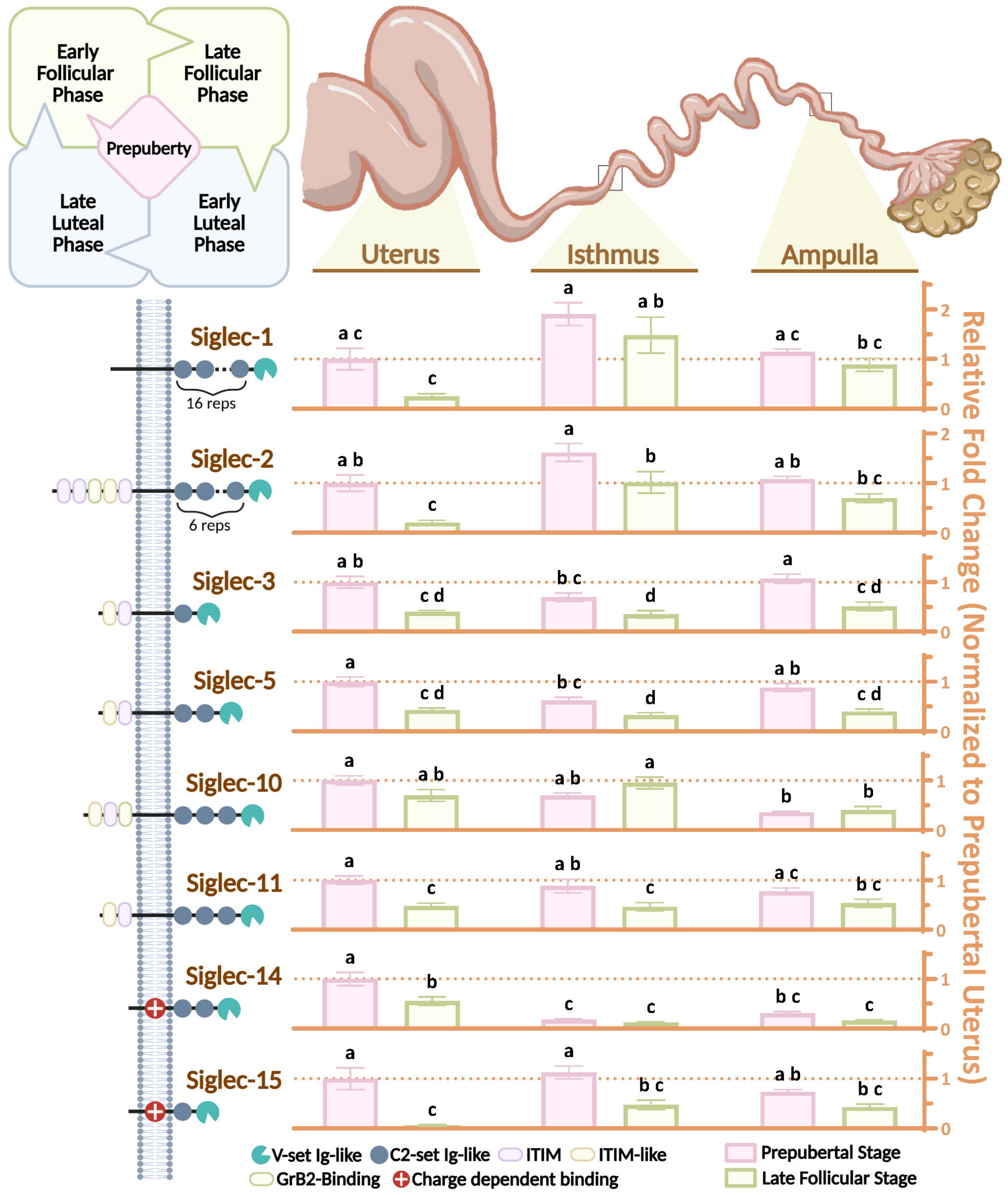
Gene expression profiling of the porcine upper female reproductive tract at the prepubertal and late follicular stages by RT-qPCR. The upper left panel illustrates the estrous cycle, and the upper right panel shows one side of the upper female reproductive tract, from the uterus (left) to the ovary (right). The lower left panel shows the predicted structural features of porcine Siglecs, based on Crocker et al. (2007)(53) and domain predictions from Pfam and InterPro. The lower right panel presents RT-qPCR analysis of eight Siglec genes in the uterus, isthmus, and ampulla from non-cycling prepubertal and late follicular stage gilts. Expression levels are shown as relative fold change ± SEM, normalized to the prepubertal uterus for each respective gene (n = 12 biological replicates). Statistical significance was determined by two-way ANOVA followed by Tukey’s post hoc multiple comparisons test. Groups not sharing the same lowercase letter are significantly different (P < 0.05). The dashed line at y = 1 represents no change relative to the prepubertal uterus. Partially created using BioRender.

To determine whether Siglec proteins were present within the oviduct epithelium, immunofluorescence staining was performed on fresh-frozen isthmus sections collected from five physiological groups spanning sexual maturation and the estrous cycle: prepubertal gilts, late follicular and late luteal gilts, and late follicular and late luteal sows. Despite limited availability of commercial Siglec antibodies, we detected Siglecs-1, -3, -5, -10, and -15 proteins within the epithelial region of the isthmus (**Fig. 2**). Siglec-1 staining was weak, whereas Siglecs-3, -5, and -10 showed moderate staining across all reproductive stages examined. Siglec-15 exhibited particularly strong staining, with mean fluorescence intensity exceeding that observed in spleen (control) by more than fourfold across all maturation stages (**Fig. 2**). Siglec-1 signal also varied with reproductive status, showing stronger staining in late follicular gilts and late luteal sows than in prepubertal gilts (**Fig. 2**).

**Fig. 2.**
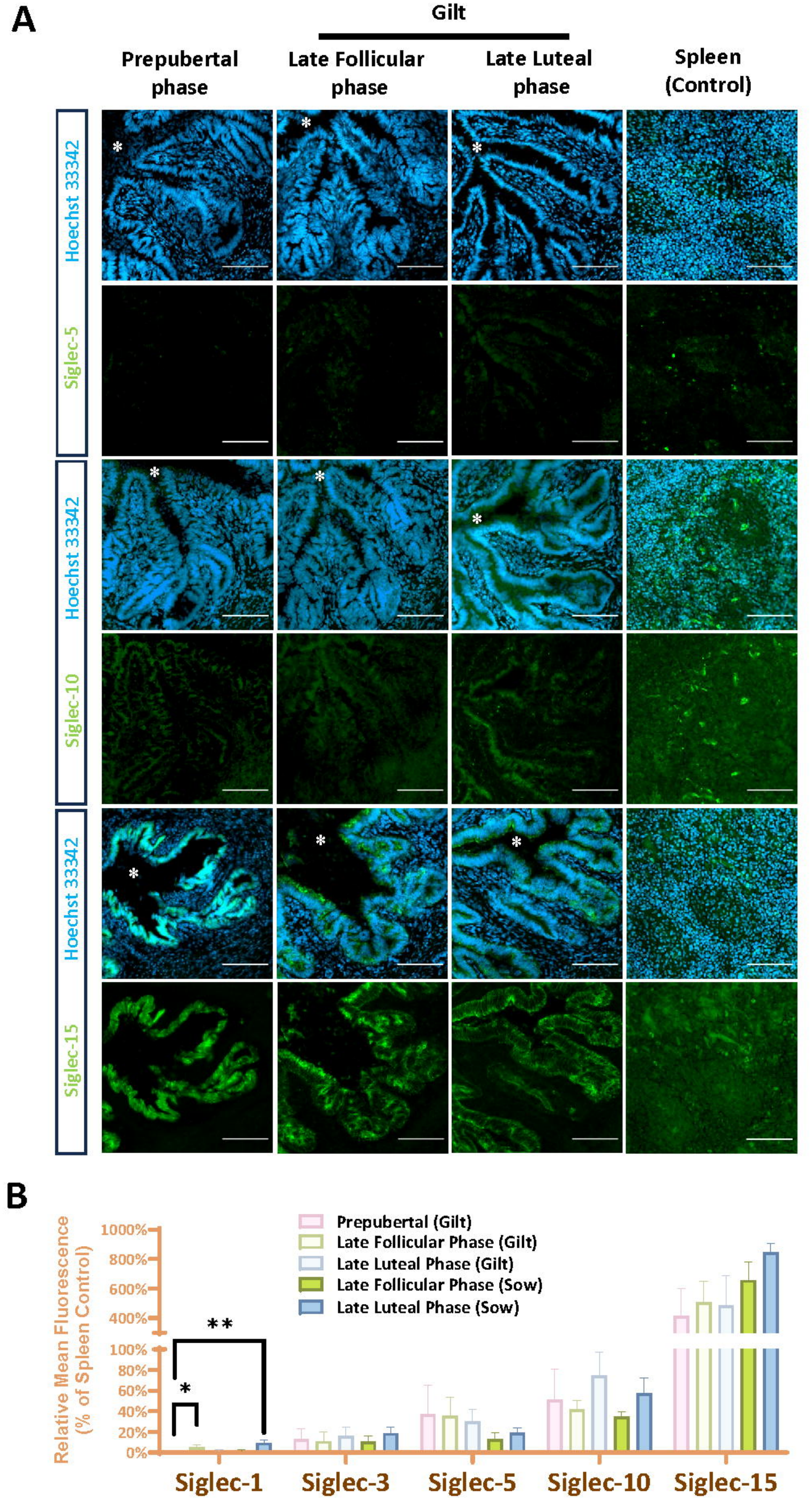
Immunofluorescent expression profiles of Siglec proteins in the porcine oviductal isthmus across sexual maturation and the estrous cycle. Siglec-1, Siglec-3, Siglec-5, Siglec-10, and Siglec-15 protein expression was evaluated in the isthmus across five physiological groups spanning sexual maturation and the estrous cycle: prepubertal gilts, late follicular phase gilts, late luteal phase gilts, late follicular sows, and late luteal sows. (A) Representative confocal images of Siglec immunolabeling (green) with Hoechst 33342 nuclear counterstain, shown for prepubertal, late follicular, and late luteal phase gilts alongside the spleen positive control; images are representative of the groups quantified in (B). Asterisks in (A) indicate the oviduct lumen. (B) Relative mean fluorescence intensity (MFI), calculated as the mean fluorescence intensity within the oviductal epithelial layer and expressed as a percentage of the spleen positive control, for all five groups. Data are presented as mean ± SEM (n = 4–6 biological replicates). Statistical analysis was performed using one-way ANOVA followed by Tukey’s post hoc test for pairwise comparisons. In (B), asterisks denote statistically significant differences among groups (**P < 0.01, *P < 0.05)

### O- and N-Glycomic Analysis Identified Sialylated Structures on Sperm with α2,3-linked Sialic Acids as the Dominant Linkage

N-glycomic, O-glycomic, and glycolipidomic analyses were performed at the Complex Carbohydrate Research Center to determine whether sialic acid-containing glycoforms are present in porcine sperm. O-glycomic analysis revealed both sialylated and non-sialylated structures. The most abundant O-glycan, (Gal)_2_(GlcNAc)_1_(GalNAc)_1_, comprised 42% of the O-glycome, whereas sialylated structures made up 8% of the O-glycome (**Fig. 3A**). A complete list of identified O-glycans and their relative abundance is in **Supplemental Table S1**.

**Fig 3.**
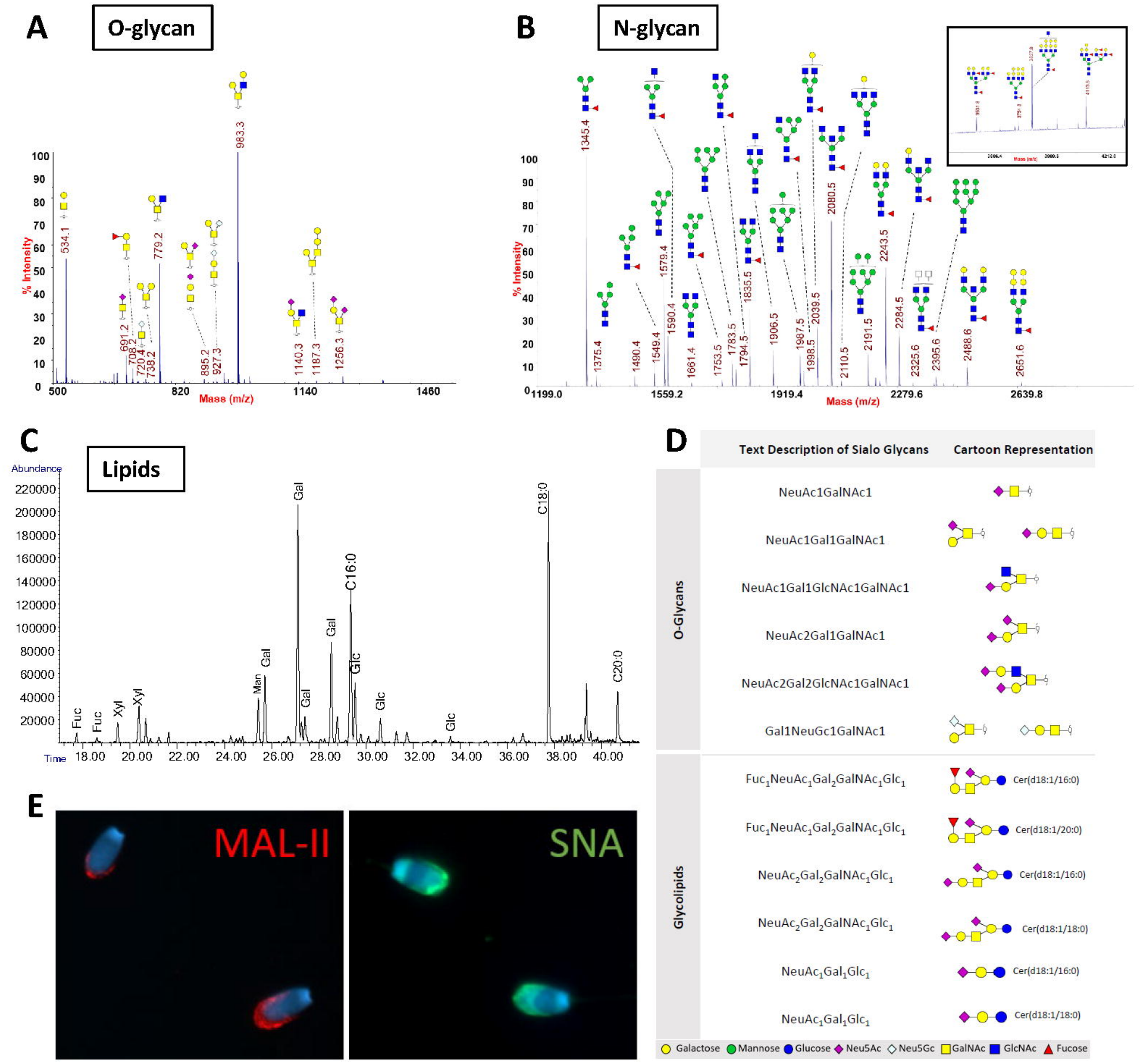
Characterization of Sperm Glycans. (A) O-glycan MALDI-TOF/TOF results, (B) N-glycan MALDI-TOF/TOF results, (C) Glycosyl composition and fatty acid analysis by GC-MS of TMS-derivatized methyl glycosides. (D) Table showing the sialic acid-terminating glycans profiled on porcine sperm. (E) MAL-II and SNA lectins bind to α-2,3- and α-2,6-linked sialic acids, respectively, on the acrosomal region of porcine sperm. Images are representative of three (MAL-II) and four (SNA) biological replicates (n = 183 and 296 sperm, respectively). Acrosomal staining was observed in 90% of MAL-II- and 80% of SNA-stained sperm; the remaining sperm showed other staining patterns or were unstained.

Sialic acid linkage was determined by ESI-MS^n^ fragmentation, which enabled identification of diagnostic fragment ions corresponding to α2,3 and α2,6-linked sialic acids (34–36). These analyses indicate that porcine sperm predominantly display α2,3-linked sialic acids, with α2,6-linked structures detected at a substantially lower abundance. However, due to the low abundance of the desired fragment ion peak (m/z 211), the differences in intensity of diagnostic ions were difficult to observe; thus, linkage assignment for all sialylated species could not be confidently resolved. An example of MS^5^ spectra is shown in **Supplemental Fig. S1A**.

N-glycomic analysis by MALDI-MS and ESI-MS/MS identified oligomannose-, hybrid-, and complex-type N-glycans, including structures bearing terminal galactose and N-acetylhexosamine residues (**Fig. 3B**). No sialic acid-containing N-glycans were detected. Low-abundance Lewis structures were observed, consistent with previous reports in human sperm (37). Bisecting GlcNAc - β1,4-linked GlcNAc attached to the core β-mannose residue - and previously noted on human sperm (25), were also identified and confirmed by MS/MS analysis (38).

The most abundant N-glycan was (Fuc)_1_(Man)_3_(GlcNAc)_2_, accounting for approximately 20% of the N-glycome. Aside from (Man)_2_ /(Man)_3_(HexNAc)_2_ (∼10%), the most abundant glycans were complex core fucosylated structures (**Fig. 3B**) (39). A full list of N-glycans and their relative abundance is in **Supplemental Table S2**.

### Glycolipid Analysis Identified Four Unique Glycoforms and Eight Glycolipids

Glycosyl composition analysis by GC-MS was performed to determine monosaccharide content and lipid chain lengths. This analysis confirmed the presence of mannose, galactose, glucose, and fucose in the samples. Due to limitations in sample processing, N-acetylhexosamines could not be distinguished from hexosamines. Fatty acid analysis identified lipid chain lengths of C16:0, C18:0, and C20:0 **(Fig. 3C)**.

Glycolipid profiling by ESI-MS/MS identified eight distinct glycolipids comprising four unique glycan headgroups (glycoforms) presented on a range of ceramide backbones; the same glycoform was frequently detected on more than one ceramide. Three of the four glycoforms were sialylated, including sialyllactose (Neu5Ac1Gal1Glc1), and these accounted for six of the eight glycolipids. The most abundant species carried the neutral lactose (Gal1Glc1) headgroup, with lactosylceramides accounting for approximately 66% of total glycolipid abundance (**Supplemental Table S3**); the remaining ∼33% corresponded to the six sialylated glycolipids (**Fig. 3D; Supplemental Table S3**). All glycolipid structures were confirmed by MS/MS (**Supplemental Fig. S1B**).

### Sperm Surface Glycans Contain Siglec Ligands

Lectins MAL II (*Maackia amurensis* lectin II) and SNA (*Sambucus nigra* lectin), which preferentially bind α2,3 and α2,6-linked sialic acids, respectively, were used to assess the distribution of sialoglycans on porcine sperm. Lectin staining revealed high heterogeneity across sperm within the same sample. In 80-90% of sperm, both α2,3- and α2,6-linked sialic acids were predominantly localized to the acrosomal region of the sperm head (**Fig. 3E**).

### Validation of Primary Oviduct Epithelial Cell Spheroids

To model oviduct physiology *in vitro*, a scalable three-dimensional primary porcine oviduct epithelial cell (POEC) spheroid system was established (40). Immunofluorescence profiling confirmed that spheroids maintain physiological fidelity, consisting of a pure epithelial population (E-cadherin^+^/cytokeratin^+^) with no detectable fibroblast (vimentin^-^) or leukocyte (CD45^-^) contamination, while retaining expression of key hormone receptors (PR and ERα) (**Fig. S2 A-F**).

Lineage analysis further demonstrated the presence of both secretory (PAX8^+^) and ciliated (acetylated α-tubulin^+^) epithelial populations, consistent with native oviduct epithelium (**Fig. S2 G and H**). Importantly, spheroids exhibited apical-basal polarity, with ciliated cells oriented outward, recapitulating the luminal architecture required for sperm binding (41) (**Fig. S2H**).

The POEC spheroid model also preserved the Siglec expression profile of native tissue, with detection of Siglecs-1, -3, -5, -10, and -15 **(Fig. 4)**.

**Fig 4.**
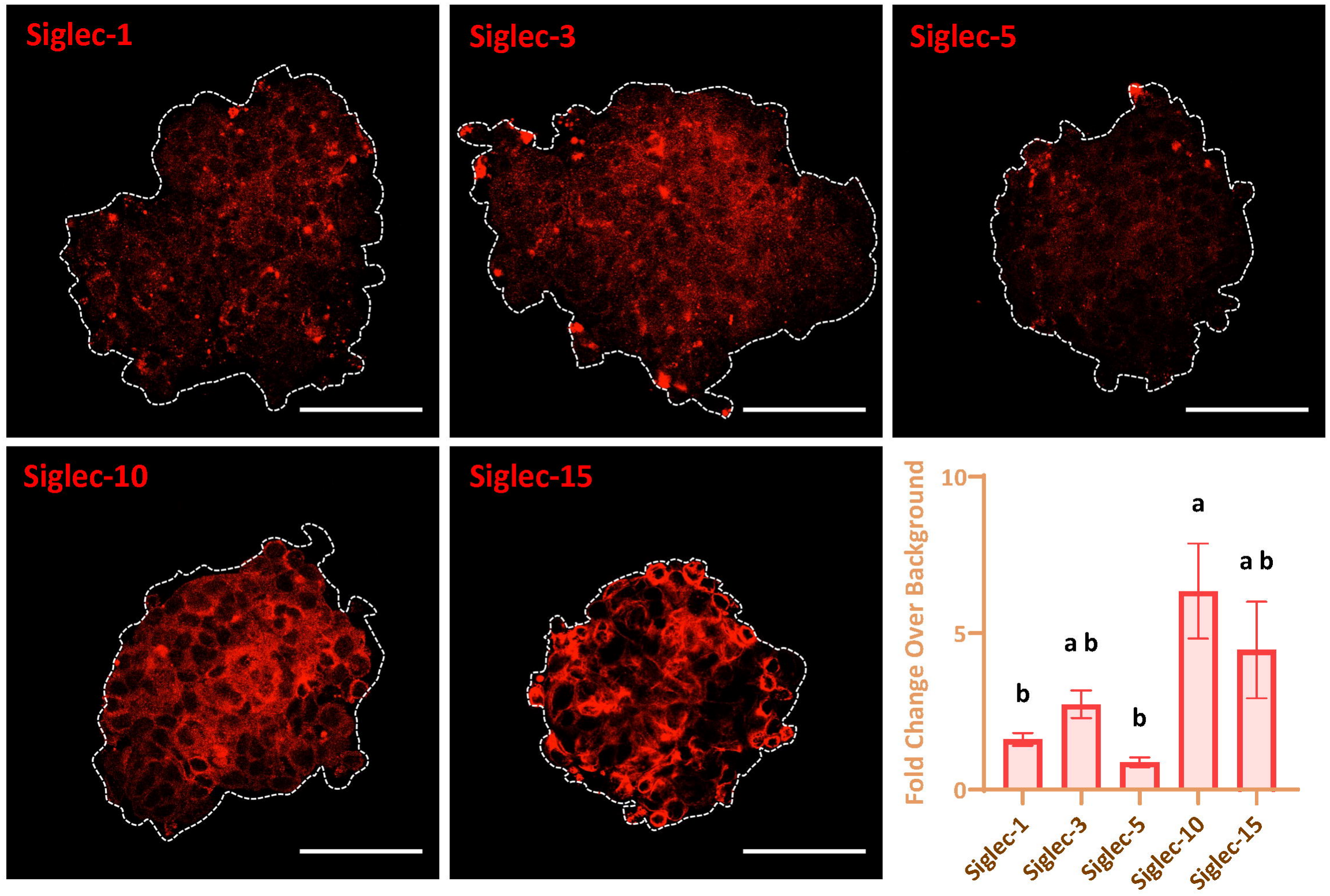
Siglec Immunofluorescence Staining on Oviduct Epithelial Cell Spheroids. Oviduct epithelial cell spheroids incubated with Siglec antibodies for Siglec-1, Siglec-3, Siglec-5, Siglec-10, and Siglec-15 were used to localize porcine Siglecs on POEC spheroids. Mouse IgG (Siglec-1, -3, -5, -10) and rabbit IgG (Siglec-15) control antibodies with secondary antibodies were used to control for non-specific binding. The scale bar is 50 μm. Images are representative of >10 biological replicates.

### Enzymatically Remodeling the Porcine Sperm Sialome

Given the diversity of Siglecs expressed on oviduct epithelial cells, we broadly perturbed sperm-Siglec interactions by enzymatically modifying the sperm sialome. Sperm were treated with neuraminidase to remove, or with sialyltransferase to add, sialic acid residues on the sperm surface (**Fig. 5A**), then labeled with lectins and analyzed by flow cytometry to confirm glycan remodeling. Neuraminidase reduced α2,3- but not α2,6-linked sialylation (**Fig. 5 B and C**), consistent with the reported preference of *Clostridium perfringens* neuraminidase for α2,3-linked sialylated glycans (42). Treatment with sialyltransferase and CMP-sialic acid, by contrast, increased both α2,6- (SNA) and α2,3-linked (MAL-II) sialic acids (**Fig. 5B and 5C**). None of the enzymatic treatments affected sperm motility or viability (**Fig. S3 A & B**).

**Fig. 5.**
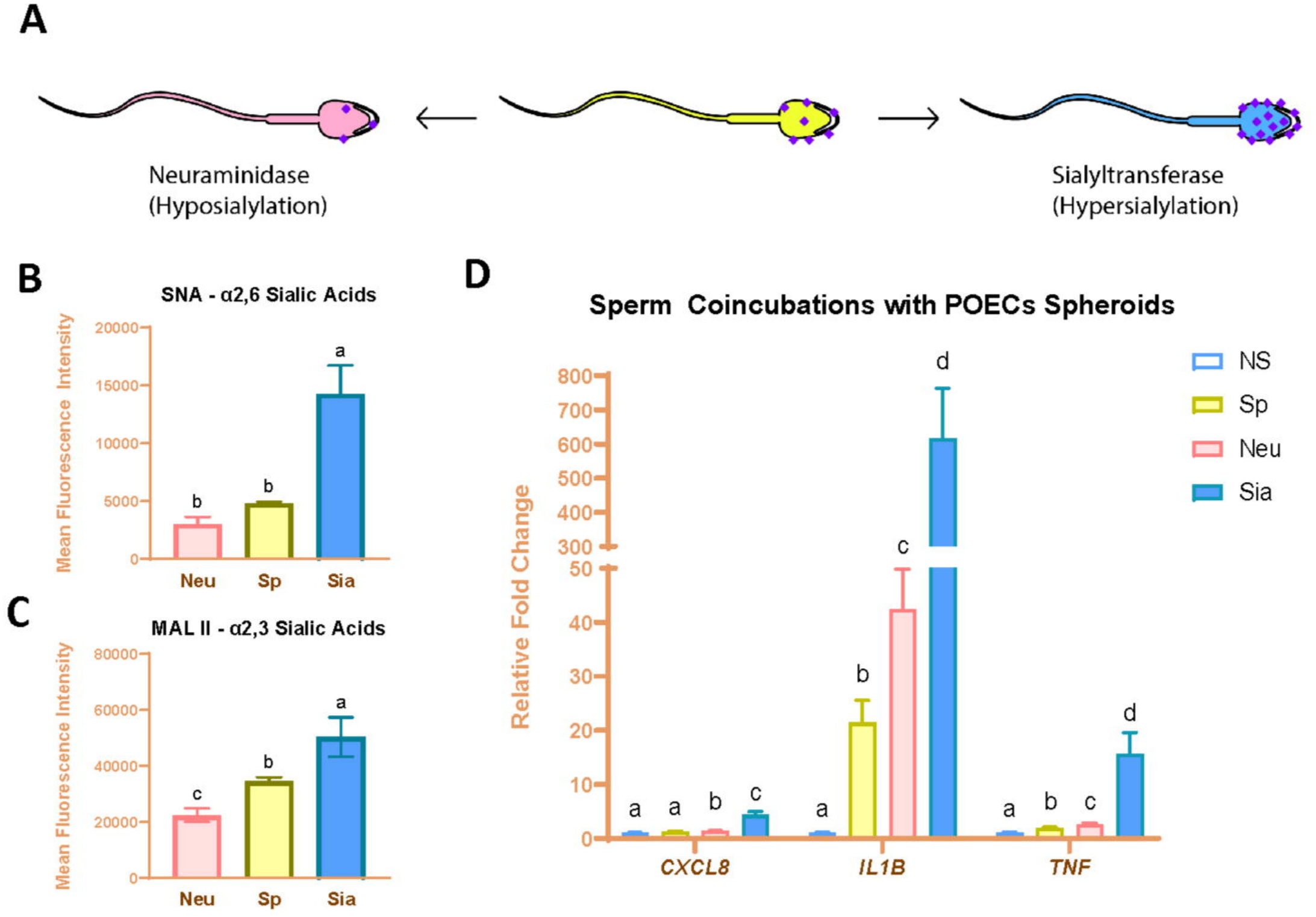
Enzymatic modification of porcine sperm sialic acids alters POEC spheroid transcription of immune mediators. (A) Schematic of the enzymatic treatments applied to sperm. Sperm were pretreated for 30 min at 37 °C with either 1 U/mL neuraminidase from *Clostridium perfringens* (Neu) to induce hyposialylation or 0.1 U/mL α2,6-sialyltransferase from *Photobacterium damsela* (Sia) to induce hypersialylation. (B and C) Mean fluorescence intensity (MFI) from flow cytometry using the MAL-II (B) and SNA (C) lectins to quantify α2,3- and α2,6-linked sialic acids, respectively, following enzymatic treatment (n=3). (D) Representative images of sperm (red) bound to POEC spheroids (blue) following co-incubation. Scale bar is 100 μm. (E and F) Relative fold change in CXCL8, IL1B, and TNF expression in POEC spheroids incubated for 12 h at 37°C with enzymatically modified sperm: neuraminidase-treated sperm (E) and sialyltransferase-treated sperm (F). NS, no-sperm control; Sp, untreated sperm control; Neu, neuraminidase-treated sperm; Sia, sialyltransferase-treated sperm. Data are presented as mean ± SEM. Data in (B) and (C) were analyzed by one-way ANOVA. Data in (E) and (F) were analyzed by mixed-effects analysis with the Geisser–Greenhouse correction (n=4). Tukey’s post hoc test was used for pairwise comparisons. Different lowercase letters (a, b, c) denote statistically significant differences (P < 0.05).

### Sperm Sialylation Modulates Oviductal Cytokine Expression

To determine how alterations in sperm sialic acid content affect the female immune response, we co-incubated POEC spheroids with enzymatically modified sperm (**Fig. 5D**) and measured expression of key cytokine and chemokine genes. In the first experiment, relative to sperm-free control spheroids, untreated sperm caused a modest 5-fold increase in *IL1B*. Hyposialylated sperm generated by neuraminidase treatment produced a more pronounced 36-fold change in *IL1B*, accompanied by a mild upregulation of *CXCL8* and *TNF*, indicating that a deficiency in sperm sialic acids enhanced pro-inflammatory signaling (**Fig. 5E**).

Interestingly, in our second experiment, hypersialylated sperm generated by sialyltransferase treatment also elicited a strong inflammatory response. In addition to increasing *CXCL8* and *TNF* expression, co-incubations with hypersialylated sperm induced a dramatic 332-fold increase in *IL1B* relative to sperm-free controls (**Fig. 5F**). Hypersialylated sperm also induced modest, but significant increases in *IL1A*, *IL6*, and *NFKB1*, whereas expression of *IL10*, *CCL24*, *TGFB1*, *TGFB2*, and *TLR4* remained unchanged for all treatments (**Fig. S4**). Untreated sperm in this second experiment elicited a stronger baseline response than in the first (17-fold vs 5-fold), which we attribute to biological variation between the cell preparations used to generate the spheroids and the sperm batches used in each experiment.

## Discussion

In this study, we comprehensively mapped the porcine sperm glycome, characterized the expression of sialic acid-binding immunoglobulin-type lectins (Siglecs) along the female reproductive tract, and demonstrated that perturbation of sperm surface sialylation directly alters oviduct epithelial *IL1B*, *CXCL8*, and *TNF* expression in response to sperm. Our glycomic analysis revealed the presence of sialoglycans within the O-linked and glycolipid fractions. Linkage analysis confirmed that while both α2,3- and α2,6-linked sialic acid residues are present on the sperm surface, α2,3 configurations represent the predominant linkage. Furthermore, by profiling Siglec expression across the uterus, isthmus, and ampulla via qPCR – and validating these patterns by immunofluorescence in the isthmus – we established the abundance of inhibitory Siglecs in the sperm reservoir. In addition, we demonstrated that our *in vitro* 3D oviduct epithelial cell spheroid system replicates *in vivo* Siglec expression patterns. Combining this oviduct spheroid system with enzymatically modified sperm yielded a robust upregulation of the pro-inflammatory cytokines *IL1B*, *CXCL8*, and *TNF* in response to both hyposialylated and hypersialylated sperm. This structural and functional disruption highlights the importance of sperm surface sialylation in maintaining immune homeostasis during sperm-oviduct interactions.

Glycan complexity is driven by variation in monosaccharide composition, anomeric configurations, internal linkages, and capping of the terminal residues with single or multiple sialic acids. Each structural modification can affect how a sialoglycan binds its cognate Siglec receptor (43, 44). While previous studies noted the presence of sialylated glycans on the porcine sperm surface (26, 45, 46), none have profiled the full porcine sperm sialome. Our characterization of N- and O-glycans and glycolipids in porcine sperm revealed a structural architecture partly reminiscent of the human sperm N-linked glycome, with both species sharing high-mannose glycans, bisecting glycans, and Lewis structures (25). However, we did not detect sialic acid-containing structures within the N-linked glycan fraction of porcine sperm, diverging from human profiles (25). While this contrasts with a recent report identifying both α2,3 and α2,6 sialylation on porcine sperm N-glycans (46), we hypothesize that this discrepancy stems from differences in glycan purification methodologies and instrumentation sensitivities. Nonetheless, we identified unique N-linked glycan peaks absent in human sperm (25, 39), alongside O-linked and glycolipid structures containing terminal sialic acids previously found in porcine pancreatic islets (39). These analyses characterize the O-glycans and glycolipids on mammalian spermatozoa, which have been less well defined than N-glycans. Among these identified configurations, several stand out as high-affinity candidate Siglec ligands, including the O-glycans NeuAc_1_GalNAc_1_, NeuGc_1_GalNAc_1_, NeuAc_2_Gal_1_GalNAc_1,_ as well as glycolipids NeuAc_2_Gal_1_GalNAc_1_Gal_1_Glc_1_, Fuc_1_Gal_1_GalNAc_1_NeuAc_1_Gal_1_Glc_1_. Linkage analysis of the sialylated glycans highlighted a mixture of α2,3 and α2,6-linked sialic acids, with α2,3 being more abundant. Notably, the proportion of sialic acid-terminating glycans is lower than in human sperm (25), highlighting species-specific differences.

The functional roles of sialoglycans found on the sperm glycocalyx have historically been overlooked, despite early evidence tying them to immune evasion and survival (27). Herein, we demonstrated that stripping native sialic acids with neuraminidase drives an inflammatory response, a 36-fold increase in proinflammatory *IL1B* transcripts (**Fig. 5E**). Intriguingly, increasing sperm surface sialylation through α2,6 sialyltransferase treatment produced a more pronounced inflammatory outcome. We observed that this treatment increased both α2,6- and α2,3-linked lectin signal (**Fig. 5 B,C**). This dual increase likely reflects the relaxed substrate specificity reported for bacterial α2,6 sialyltransferase (47) combined with the known cross-reactivity of MAL-II lectin. This non-physiological excess of sialylated glycans provoked a severe inflammatory response, driving a dramatic ∼332-fold spike in *IL1B* expression alongside the synchronized upregulation of *CXCL8* and *TNF* relative to sperm-free controls (**Fig. 5F**). These findings suggest that sperm-mediated immune quiescence within the female reproductive tract depends on an optimal range of surface sialylation. Deviations in either direction increased inflammatory signaling, consistent with the possibility that altered Siglec engagement disrupts the immune-quiescent environment that normally supports sperm survival.

When contrasted with the mouse and human uterine endometrium, the porcine female reproductive tract expresses a broader repertoire of Siglecs, including five involved in immune suppression (Siglecs-2, -3, -5, -10, and -11). In contrast, the human uterine endometrium expresses only three Siglecs, two inhibitory and one activating (31). We hypothesize that uterine immune inhibitory signaling is insufficient to override sperm clearance within the uterine cavity, owing to the massive influx of activating leukocytes and the rapid inflammatory response triggered by insemination (3–5, 48). Conversely, the oviduct demands a sperm-supportive microenvironment. The prolonged sperm-oviduct interactions within the oviductal reservoir, coupled with a rich density of inhibitory Siglecs, favor the localized transcription of immunoinhibitory mediators designed to boost sperm survival (21). Such differences may reflect the distinct immune requirements of the porcine oviduct, which functions as a sperm reservoir and requires sustained immune quiescence before ovulation.

While sperm-Siglec signaling has been proposed to support gamete transit within the broader female reproductive tract (31), our findings extend this to the oviductal reservoir, supporting a role for sperm-Siglec signaling at the site of sperm storage. Our findings show that sperm position these immunomodulatory sialoglycans on the apical region of the head, the precise region responsible for adhering to the female tract epithelium. This puts them in spatial alignment to interact with the array of eight oviductal Siglecs identified in the lower oviduct. Perturbing these specialized sialic acid-containing glycans directly provokes a pro-inflammatory transcriptomic response in the oviduct epithelium. This supports a role for the sperm-oviductal Siglec axis in maintaining an immune-quiescent microenvironment suitable for prolonged sperm storage between semen deposition and fertilization. The broad repertoire of CD33-related Siglecs in the porcine reproductive tract is also notable in light of the reported correlation between CD33-related Siglec number and maximum reproductive lifespan across mammals, which has been linked to limiting reactive oxygen species production in innate immune cells (49).

Several lines of evidence suggest that the sperm sialoglycan–Siglec axis described here is not restricted to pigs. In humans, Siglec-10 is expressed primarily by the epithelium of the pre-menopausal endometrium (31). Human sperm bind recombinant Siglec-9 and Siglec-10, and their binding to Siglec-10 requires an intact sialic acid binding site (31). A subset of human sperm also carries CD24, a known Siglec-10 ligand (31). In mice, Siglec-3 (CD33) is enriched in the uterine epithelium (31). The epithelial Siglec-10 we detected in the porcine isthmus therefore parallels its expression in the human uterus. Sperm of other mammals are similarly coated with sialoglycans that modulate their passage through the female tract. Notably, desialylated bovine sperm are less motile and penetrate estrous cervical mucus poorly (50), desialylated mouse sperm are more readily phagocytosed (51), and men homozygous for a variant of the highly sialylated sperm-coating protein β-defensin 126 produce sperm with impaired penetration of a cervical mucus surrogate and have reduced fertility (52). Although the CD33-related Siglecs vary among mammals, Siglec-1 and Siglec-15, both detected in the porcine oviduct, are conserved across mammals (53). In fact, Siglec-15 is conserved throughout vertebrate evolution and preferentially binds sialyl-Tn (Neu5Acα2-6GalNAc) (54), consistent with the NeuAc_1_GalNAc_1_ composition we detected on porcine sperm. In the human fallopian tube, public expression data show Siglec-1, -3, -5 and -10 mainly in resident macrophages, monocytes and mast cells, whereas epithelial expression is limited to CD22 (Siglec-2) transcripts in secretory cells and low Siglec-5 protein in the Human Protein Atlas (55, 56). Because these data come from donors of varied ages and unspecified reproductive stage, whether the human oviductal epithelium expresses Siglecs during sperm storage remains an important question for future work. If conserved, this axis may offer a target for improving fertility outcomes in both livestock production and human medicine.

## Materials and Methods

### Tissue Collection

Female reproductive tracts were collected from Rantoul Foods (Rantoul, Illinois) and Calihan Pork Processors (Peoria, Illinois). All reproductive tracts were transported to the lab and processed within 1-2 h of slaughter. No experiments on live animals were performed. The stage of estrus was estimated based on ovarian morphology (57). Tissue samples were either snap-frozen for RNA extraction or frozen in OCT compound (Tissue Tek) for immunofluorescence. Prepubertal gilts were used as the source of oviduct epithelial cells for all spheroid experiments because their reproductive tracts had not been exposed to cyclic ovarian steroids, semen, or pregnancy. This provided a consistent physiological baseline and minimized variability associated with estrous cycle stage and reproductive history. Postpubertal cycling virgin gilts and parous sows were used only to assess whether Siglec expression changes with sexual maturity and across the estrous cycle.

### RT-qPCR

The mRNA sequence for Siglec-1 (curated) and predicted sequences for Siglecs-2, -3, -5, -10, -11, -14, and -15 were recovered from GenBank (NCBI). Siglec-4 was excluded from this study as it is exclusive to nervous tissues (58). Oligonucleotide primers for each gene were designed using NCBI’s Primer-BLAST and synthesized by Invitrogen or Integrated DNA Technologies (IDT). Primer sequences are listed in **Supplemental Table S4**. RNA was extracted using TRIzol (Invitrogen). RNA concentration and purity were assessed using a NanoDrop 1000 Spectrophotometer (Thermo Fisher Scientific). Only samples with a 260 nm/280 nm absorbance ratio ≥ 1.9 were used. qPCR reactions were performed using SYBR-Green chemistry (Applied Biosystems) on a Quant Studio 5 system (Applied Biosystems). Relative expression of target genes was calculated using the 2^−ΔΔCt^ method (59), using *GAPDH* as a reference gene.

### Immunofluorescence Staining of Reproductive Tracts

Tissue OCT blocks were sectioned (7 µm), and slides were stored at -20°C. For staining, slides were air-dried overnight, washed in TBS-T (0.1 M Tris-HCl, 0.15 M NaCl, 0.1% Tween 20), and fixed in 4% paraformaldehyde. Slides were washed in TBS-T, blocked in goat serum, and incubated overnight at 4°C in primary antibody (1:200 dilution). Slides were washed and incubated in secondary antibodies (1:1000) for 2 h at 22°C. Nuclei were counterstained with Hoechst (10 μg/ml). Slides were mounted using Vectashield mounting medium (Vector Labs) and imaged using an AxioScan Z1 Slide Scanner (Zeiss). Non-specific staining was assessed using species-matched IgG isotype controls. A complete list of primary antibodies is in **Supplemental Table S5**.

### Porcine Sperm Protein Extraction

Semen was collected and pooled from three sexually mature Large White Composite males. Semen samples were washed in PBS and sperm pellets were stored at -20°C before shipment to the Complex Carbohydrate Research Center (Athens, Georgia).

Five hundred micrograms of sperm pellet were washed with PBS and lysed in urea buffer (8 M urea, 200 mM Tris-HCl, 100 mM DTT) for 60 min at 45°C. Lysates were centrifuged (14,000 x g, 15 min) and the supernatant was transferred to a 10 kDa molecular weight cut-off (MWCO) Amicon ultracentrifuge filter (Millipore Sigma). The pellet was washed with 50 mM ammonium bicarbonate, and the resulting supernatants were pooled into the MWCO filter. Material retained by the filter was recombined with the final cell pellet to maximize protein recovery and resuspended in ammonium bicarbonate.

### N-Glycan and O-Glycan Release from Sperm Proteins

Approximately 100 µg of sperm protein extract was digested with PNGase F (2 µL, 1,000 U; New England Biolabs) at 37°C for 48 h, with an additional 2 µL of PNGase F added after 24 h. The samples were pelleted, and the supernatant was passed through a 10 kDa MWCO filter. The pellet was washed with ammonium bicarbonate, and the supernatant was passed through the 10 kDa filter. This was repeated. Released N-glycans (filtrate) were pooled, loaded onto a C18 cartridge (Resprep, 26030), eluted with 5% acetic acid, and lyophilized. Lyophilized samples were permethylated as described below. The sample remaining in the filter, which contains the O-glycoprotein portion, was combined with the cell pellet, lyophilized and subjected to reductive β-elimination. Two hundred fifty µL of 50 mM sodium hydroxide (NaOH) was added to the dried sample. The pH was checked to confirm alkaline conditions. Nineteen milligrams per 250 µL sodium borohydride (NaBH_4_) in 50 mM NaOH was added and the sample was vortexed and incubated at 45°C for 18 h. After cooling to 22°C, the sample was neutralized by adding 10% acetic acid dropwise until bubble formation stopped. The neutralized sample was loaded onto a packed ion exchange resin (DOWEX H+) in a poly-prep chromatography column (Bio-Rad, 731-1550). The column was washed with 5% acetic acid and the flow-through was loaded onto a C18 column, eluted with 5% acetic acid, and lyophilized. Borates were removed by adding 500 µL of MeOH: acetic acid (9:1) and drying under a stream of N_2_. This process was repeated 5 times. Dried samples were permethylated as described below.

### Glycolipid Extraction and Purification

An additional aliquot of the purified protein was used for glycolipid extraction. Lipids were extracted using the Folch method (chloroform/methanol/water, 4:8:3, v/v/v). The supernatant was removed, and the process was repeated twice. Supernatants were combined and dried under a stream of N_2_. To remove phosphoglycerolipids, samples were saponified in 1 mL of 0.5 M KOH in MeOH (methanol:water 95:5 v/v) and incubated at 37°C overnight. Following incubation, 1 mL of 5% acetic acid was added to the reaction on ice. Samples were desalted with a C18 Sep-Pak cartridge (Waters Corp), eluted with MeOH and dried under N_2_. Free fatty acids were removed by hexane extraction. Lipid pellets were dried and permethylated as described below.

### Glycan Per-O-Methylation for Mass Spectrometry

A DMSO/NaOH base was made by combining 100 µL 50% NaOH (v/v) and 200 µL MeOH in a glass tube and vortexing. Four mL of anhydrous DMSO were added to the solution and mixed vigorously. The DMSO/NaOH slurry was washed repeatedly until no visible white precipitate remained. The resultant gel at the bottom of the tube was mixed with 1 mL of anhydrous DMSO. To the dried samples, 200 µL of DMSO was added. Three hundred µL of the DMSO/NaOH base was added, followed by 100 µL of methyl iodide. The sample vial was vortexed and then mixed using a shaker for 15 mins. The reaction was quenched using 2 mL of LC-MS grade water. Two mL of dichloromethane was added, and the solution was mixed vigorously for 30 sec to extract permethylated glycans. The sample was centrifuged (3,000 x g, 1 min) to induce phase separation. The upper water layer was removed, and the lower layer was extracted 3 times. The lower layer was transferred to a clean glass vial and dried under N_2_. The dried sample was resuspended in MeOH and used for MALDI-TOF/TOF and ESI-MS/MS analysis. MALDI-TOF/TOF analysis was performed using a TOF/TOF 5800 MALDI MS (AB Sciex) and ESI-MS/MS analysis used an Orbitrap Fusion Tribrid mass spectrometer (Thermo Fischer).

### Sialic Acid Linkage Determination

Sialic acid linkages were determined by MS^n^ fragmentation analysis. Permethylated O-glycans were dissolved in a 50:50 methanol:water solution with 1 mM lithium carbonate. The samples were injected into an Orbitrap Fusion Tribrid mass spectrometer (Thermo Fisher). MS^n^ experiments were performed to isolate and fragment the penultimate galactose residue (m/z 211.1) adjacent to sialic acids. Analysis was performed in the ion trap, using quadrupole isolation. Linkages were assigned based on diagnostic fragment ions as described by Anthony et al. (34).

### Mass Spectrometry Data Analysis

MS/MS analysis was done employing a data-dependent scan method using CID fragmentation. N- and O-glycan spectra were analyzed using GlycoWorkbench 2.0, Data Explorer (MALDI data), and Freestyle (ESI-MS/MS data). Glycolipid data were analyzed using Freestyle software, GlycoWorkbench 2.0, and Django software.

### Processing of Sperm

Porcine semen was obtained from PIC (Hendersonville, TN) and stored at 17°C for up to 24 h. Sperm motility was assessed using a CASA system (Hamilton Thorne). Only samples with ≥80% motility were used. Two mL of semen were washed in TAGP (2.0 mM CaCl_2_, 4.8 mM KCl, 1.2 mM MgCl_2_, 95 mM NaCl, 1.2 mM KH_2_PO_4_, 25 mM NaHCO_3_, 1 mM pyruvic acid, 5.56 mM glucose, 15 mM HEPES, 0.6% BSA, 1% v/v Pen/Strep, pH 7.3 – 7.4, sterile filtered) and resuspended in 1 mL of TAGP, after which sperm motility was reassessed, and concentration was determined using a hemocytometer.

### Sperm Enzymatic Treatments

Sperm concentration was adjusted to 30 × 10^6^ sperm/mL in TAGP, and 400 μL aliquots were assigned to one of the following enzymatic incubations: (1) neuraminidase from *Clostridium perfringens* (Sigma-Aldrich; 1 U/mL) or (2) α-2,6 sialyltransferase from *Photobacterium damsela* (Sigma-Aldrich; 0.1 U/mL) supplemented with CMP-sialic acid (EMD Millipore; 70 μg/mL). The pH of neuraminidase-treated sperm was adjusted to pH 6.8 in TAGP, and each enzyme incubation was at 37°C for 30 min with occasional inversion. Before co-incubation with POEC spheroids, treated sperm were washed and resuspended in 400 μL of DMEM/F12 with 10% FBS. Sperm motility analysis was assessed in five randomly selected fields per sample using a CASA system (Hamilton Thorne).

### Flow Cytometry

Enzymatically treated sperm were fixed in 4% paraformaldehyde and washed in PBS. Sperm pellets were resuspended in 3% BSA in PBS and blocked for 30 min. Sperm were centrifuged and resuspended in FITC-conjugated *Sambucus nigra* agglutinin (SNA; Vector Laboratories) and biotinylated *Maackia amurensis* lectin II (MAL II; Vector Laboratories), each at a final concentration of 30 μg/mL in PBS. Samples were incubated for 1 h at 22°C with gentle mixing. Sperm were washed in PBS and resuspended in a secondary staining solution containing streptavidin-Cy5 (2 μg/mL) and Hoechst 33342 (10 μg/mL) in PBS for 30 min at 22°C with gentle mixing. Samples were washed in PBS for flow cytometry.

Flow cytometry was performed on 50,000 sperm per sample, in triplicate, using an Attune NxT Flow Cytometer (Thermo Fisher Scientific). Sperm stained alone with streptavidin-Cy5 and Hoechst 33342, but without each lectin, served as a negative control. Gating and analysis of flow cytometry data used FlowJo 11 (Becton, Dickinson & Company).

### Porcine Oviduct Epithelial Cell Spheroid Culture and Staining

Primary POEC collection was performed as previously described (60), with minor modifications. Three-dimensional POEC spheroids were generated by seeding primary POECs into AggreWell 400 plates at a density of 1.7×10^6^ cells/well. Spheroids were cultured for 48 h at 37°C with 5% CO_2_ before sperm binding assays. Siglec expression was characterized by immunofluorescence using the antibodies listed in **Supplemental Table S5** and detected using confocal microscopy (**Supplemental Fig. S2**).

For a detailed step-by-step protocol regarding spheroid assembly, optimization, and staining parameters, please see the **SI Appendix** and our publication (40).

### Incubation of POEC Spheroids with Enzymatically Treated Sperm

Mature POEC spheroids were gently collected from AggreWell 400 plates using a P1000 pipette and transferred to 15-mL conical tubes containing Basic Medium (Phenol red-free DMEM/Hams F12 1:1 supplemented with 100 U/mL penicillin, 100 μg/mL streptomycin, 1 μg/mL amphotericin B, 15 mM HEPES)(60) supplemented with 10% FBS. Spheroids were washed (50 x g, 3 min). A 24-well plate was pretreated with Anti-Adherence Rinsing Solution (STEMCELL Technologies) for 5 min and washed with PBS and then Basic Medium. For each treatment, spheroids from two AggreWell wells were pooled and distributed in four wells of a 24-well plate. Each biological replicate consisted of spheroids generated from cells derived from a different animal.

Approximately 3 × 10^6^ enzymatically treated sperm were added to each well and co-incubated with spheroids for 12 h at 37°C. Following incubation, spheroids and sperm were collected in 15 mL conical tubes, washed (100 x g, 5 min), and resuspended in TRIzol for subsequent RNA extraction and downstream qPCR analysis. Primer sequences are listed in **Supplemental Table S4**.

### Public Expression Data

Human fallopian tube RNA and protein expression data for Siglecs were obtained from the Human Protein Atlas (v25.1; www.proteinatlas.org; accessed 14 October 2026) (55, 56).

### Data Analysis

Quantitative data from RT-qPCR, immunofluorescence imaging, and flow cytometry were analyzed and graphed using GraphPad Prism 11.0.2. Depending on the experimental design, groups were compared by one-way ANOVA, two-way ANOVA, or mixed-effect analysis with Geisser-Greenhouse correction, followed by Tukey’s post hoc test for multiple comparisons (P < 0.05). The specific test applied to each data set, along with the number of replicates, is in the corresponding figure legend.

## Acknowledgments

We thank Rantoul Foods and Calihan Pork Processors for providing female reproductive tracts, and PIC for providing semen. Research reported in this publication was supported by the National Institute of General Medical Sciences under award number NIH R24GM137782 to PA, the Eunice Kennedy Shriver National Institute of Child Health and Human Development under award numbers R21HD111954 to DM and AA, and NIH F31HD108959 to LM. The content is solely the responsibility of the authors and does not necessarily represent the official views of the National Institutes of Health.

## Notes

### Competing Interest Statement

The authors have declared no competing interest.

