## Supplemental Figures for "Siglecs in the Porcine Oviduct and Sialylated Ligands on Sperm: Roles in the Formation of an Immune-Quiescent Sperm Reservoir"

### Slide 1
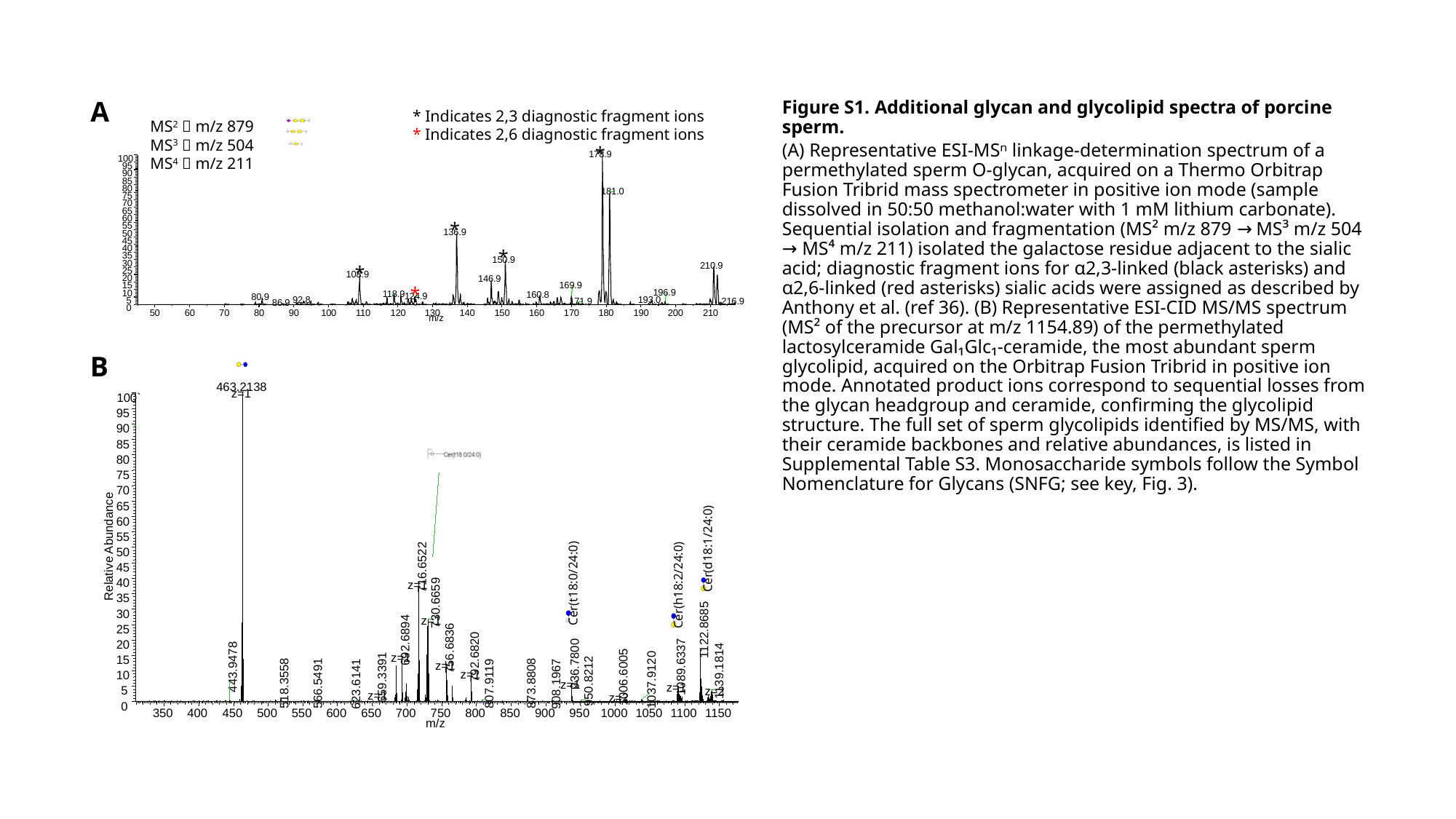

A
Figure S1. Additional glycan and glycolipid spectra of porcine sperm.
(A) Representative ESI-MSⁿ linkage-determination spectrum of a permethylated sperm O-glycan, acquired on a Thermo Orbitrap Fusion Tribrid mass spectrometer in positive ion mode (sample dissolved in 50:50 methanol:water with 1 mM lithium carbonate). Sequential isolation and fragmentation (MS² m/z 879 → MS³ m/z 504 → MS⁴ m/z 211) isolated the galactose residue adjacent to the sialic acid; diagnostic fragment ions for α2,3-linked (black asterisks) and α2,6-linked (red asterisks) sialic acids were assigned as described by Anthony et al. (ref 36). (B) Representative ESI-CID MS/MS spectrum (MS² of the precursor at m/z 1154.89) of the permethylated lactosylceramide Gal₁Glc₁-ceramide, the most abundant sperm glycolipid, acquired on the Orbitrap Fusion Tribrid in positive ion mode. Annotated product ions correspond to sequential losses from the glycan headgroup and ceramide, confirming the glycolipid structure. The full set of sperm glycolipids identified by MS/MS, with their ceramide backbones and relative abundances, is listed in Supplemental Table S3. Monosaccharide symbols follow the Symbol Nomenclature for Glycans (SNFG; see key, Fig. 3).
* Indicates 2,3 diagnostic fragment ions
* Indicates 2,6 diagnostic fragment ions
MS^2^ 🡪 m/z 879
MS^3^ 🡪 m/z 504
MS^4^ 🡪 m/z 211
*
178.9
100
95
90
85
80
181.0
75
70
65
*
60
55
136.9
50
45
*
40
35
150.9
*
30
210.9
25
108.9
20
146.9
*
15
169.9
196.9
10
118.9
160.8
124.9
80.9
92.8
193.0
5
216.9
171.9
86.9
0
50
60
70
80
90
100
110
120
130
140
150
160
170
180
190
200
210
m/z
B
463.2138
z=1
100`
95
90
85
80
75
70
65
60
55
Cer(d18:1/24:0)
Relative Abundance
50
45
716.6522
40
Cer(h18:2/24:0)
z=1
Cer(t18:0/24:0)
35
730.6659
30
z=1
25
1122.8685
692.6894
20
756.6836
z=1
15
792.6820
z=1
936.7800
1089.6337
443.9478
z=1
1139.1814
10
1006.6005
659.3391
1037.9120
z=1
950.8212
518.3558
873.8808
z=1
566.5491
807.9119
623.6141
908.1967
5
z=2
z=1
z=2
0
350
400
450
500
550
600
650
700
750
800
850
900
950
1000
1050
1100
1150
m/z

### Slide 2
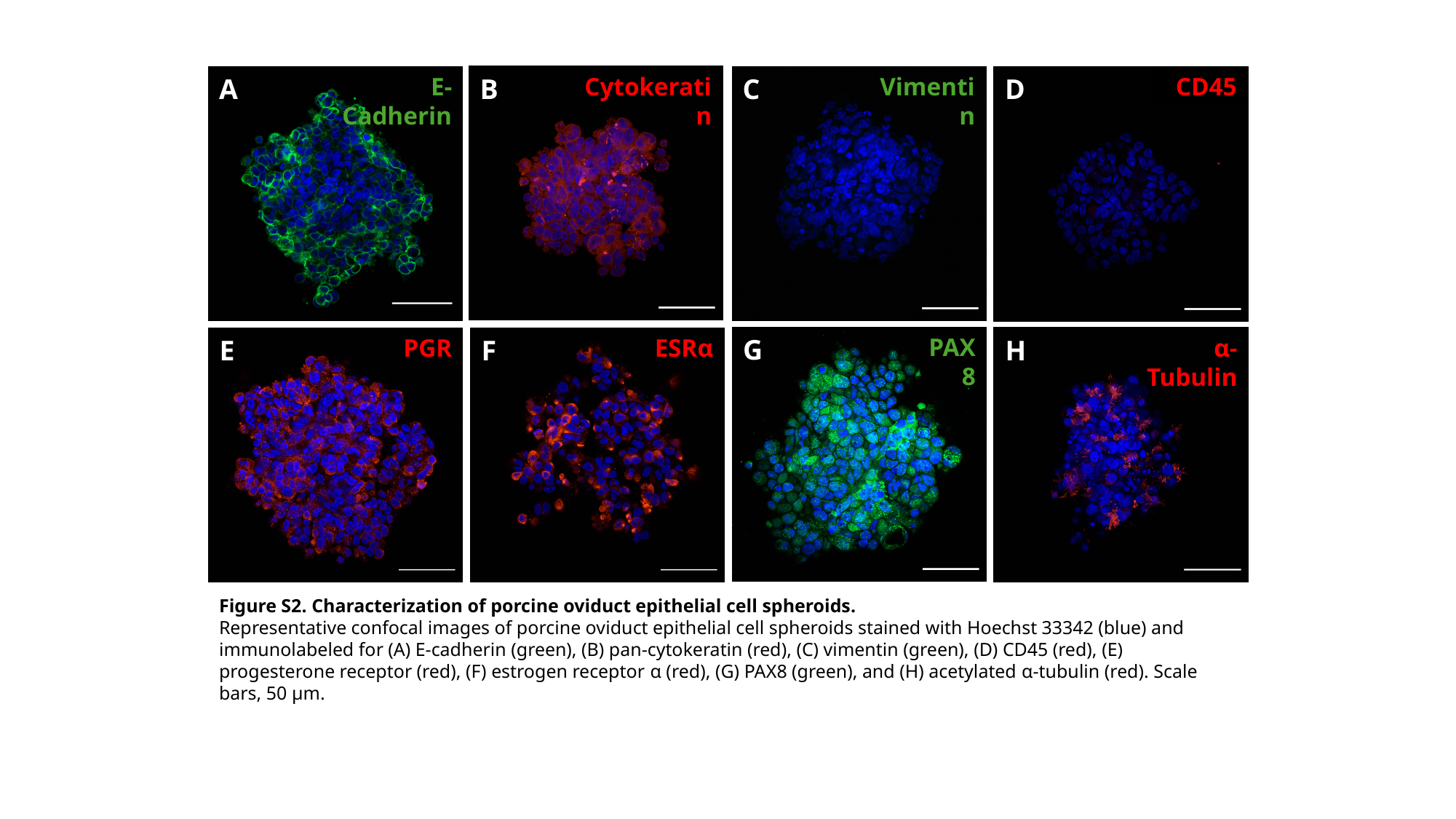

E-Cadherin
Cytokeratin
CD45
A
B
Vimentin
C
D
PAX8
PGR
G
E
F
ESRα
H
α-Tubulin
Figure S2. Characterization of porcine oviduct epithelial cell spheroids.
Representative confocal images of porcine oviduct epithelial cell spheroids stained with Hoechst 33342 (blue) and immunolabeled for (A) E-cadherin (green), (B) pan-cytokeratin (red), (C) vimentin (green), (D) CD45 (red), (E) progesterone receptor (red), (F) estrogen receptor α (red), (G) PAX8 (green), and (H) acetylated α-tubulin (red). Scale bars, 50 μm.

### Slide 3
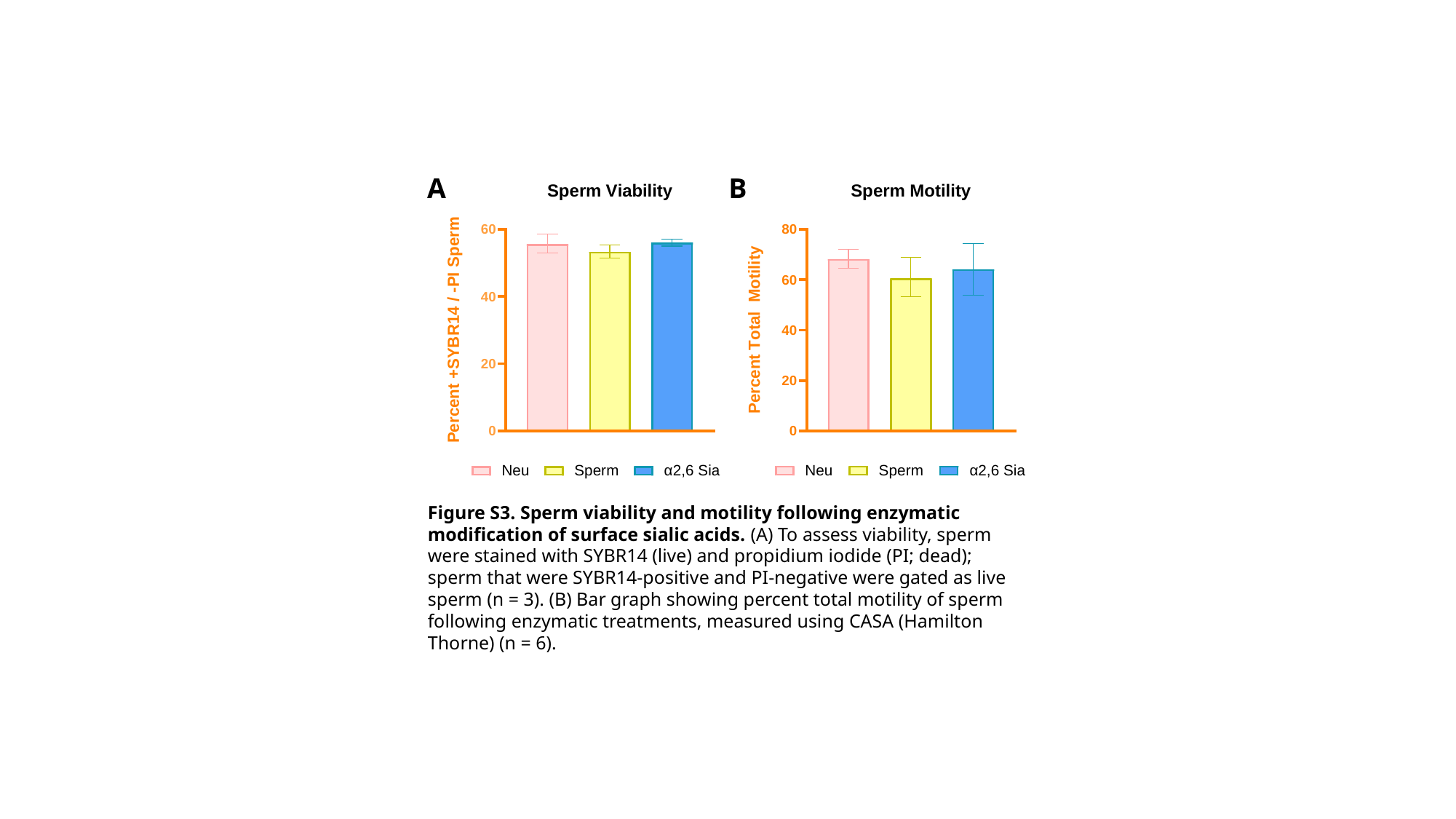

A
B
Figure S3. Sperm viability and motility following enzymatic modification of surface sialic acids. (A) To assess viability, sperm were stained with SYBR14 (live) and propidium iodide (PI; dead); sperm that were SYBR14-positive and PI-negative were gated as live sperm (n = 3). (B) Bar graph showing percent total motility of sperm following enzymatic treatments, measured using CASA (Hamilton Thorne) (n = 6).

### Slide 4
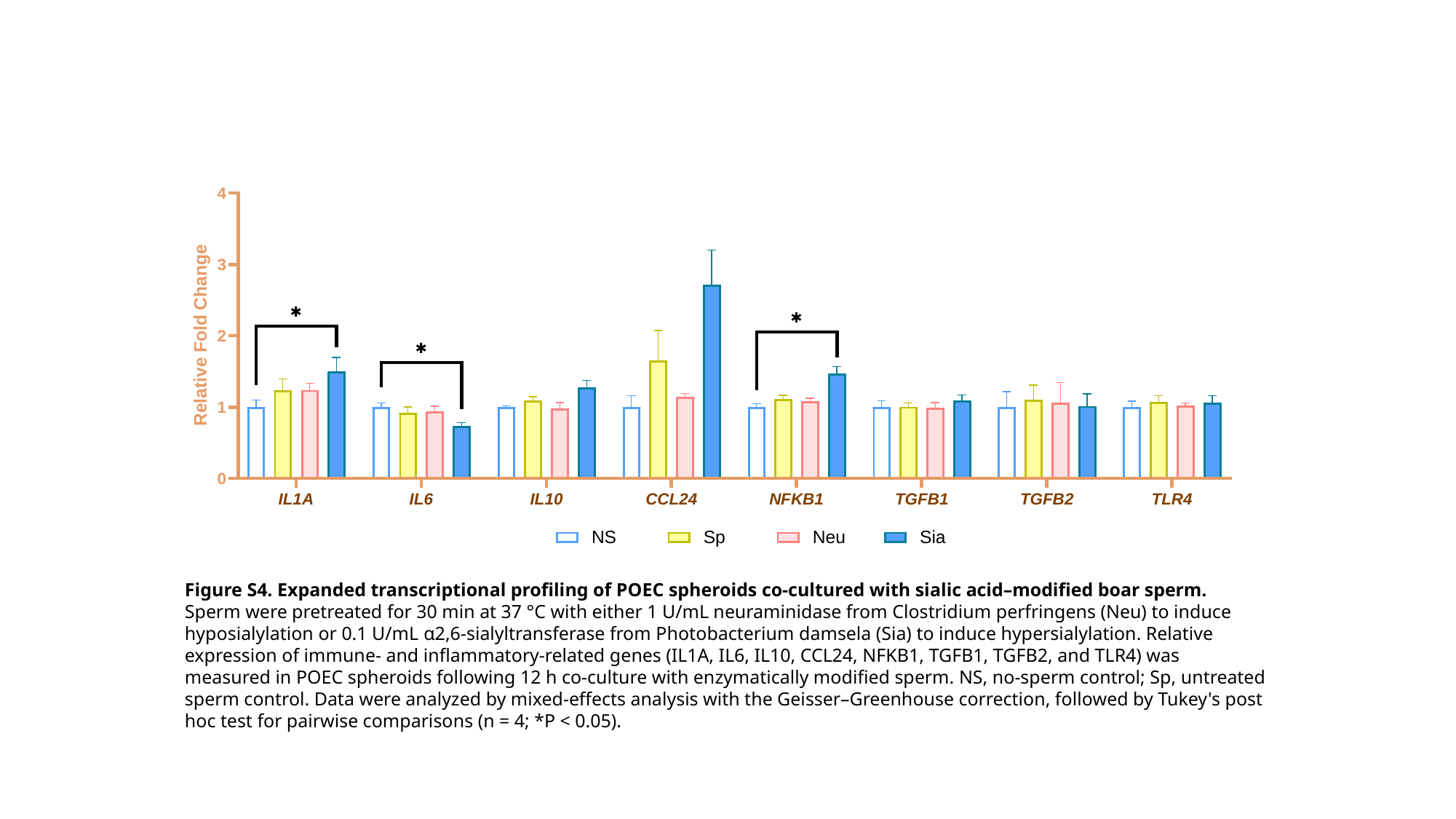

Figure S4. Expanded transcriptional profiling of POEC spheroids co-cultured with sialic acid–modified boar sperm.
Sperm were pretreated for 30 min at 37 °C with either 1 U/mL neuraminidase from Clostridium perfringens (Neu) to induce hyposialylation or 0.1 U/mL α2,6-sialyltransferase from Photobacterium damsela (Sia) to induce hypersialylation. Relative expression of immune- and inflammatory-related genes (IL1A, IL6, IL10, CCL24, NFKB1, TGFB1, TGFB2, and TLR4) was measured in POEC spheroids following 12 h co-culture with enzymatically modified sperm. NS, no-sperm control; Sp, untreated sperm control. Data were analyzed by mixed-effects analysis with the Geisser–Greenhouse correction, followed by Tukey's post hoc test for pairwise comparisons (n = 4; *P < 0.05).

### Slide 5
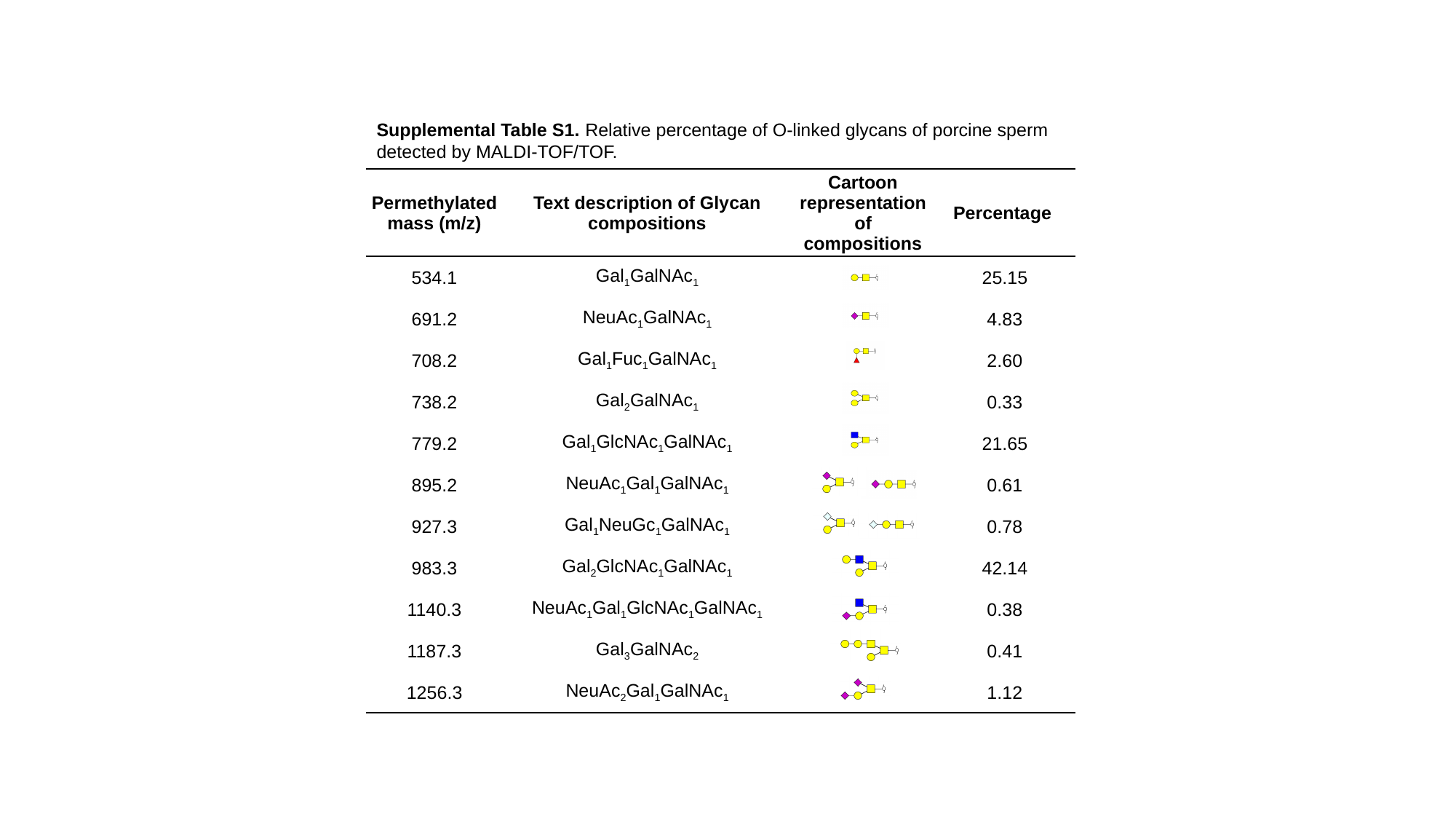

Supplemental Table S1. Relative percentage of O-linked glycans of porcine sperm detected by MALDI-TOF/TOF.
| Permethylated mass (m/z) | Text description of Glycan compositions | Cartoon representation of compositions | Percentage |
| --- | --- | --- | --- |
| 534.1 | Gal_1_GalNAc_1_ | | 25.15 |
| 691.2 | NeuAc_1_GalNAc_1_ | | 4.83 |
| 708.2 | Gal_1_Fuc_1_GalNAc_1_ | | 2.60 |
| 738.2 | Gal_2_GalNAc_1_ | | 0.33 |
| 779.2 | Gal_1_GlcNAc_1_GalNAc_1_ | | 21.65 |
| 895.2 | NeuAc_1_Gal_1_GalNAc_1_ | | 0.61 |
| 927.3 | Gal_1_NeuGc_1_GalNAc_1_ | | 0.78 |
| 983.3 | Gal_2_GlcNAc_1_GalNAc_1_ | | 42.14 |
| 1140.3 | NeuAc_1_Gal_1_GlcNAc_1_GalNAc_1_ | | 0.38 |
| 1187.3 | Gal_3_GalNAc_2_ | | 0.41 |
| 1256.3 | NeuAc_2_Gal_1_GalNAc_1_ | | 1.12 |

### Slide 6
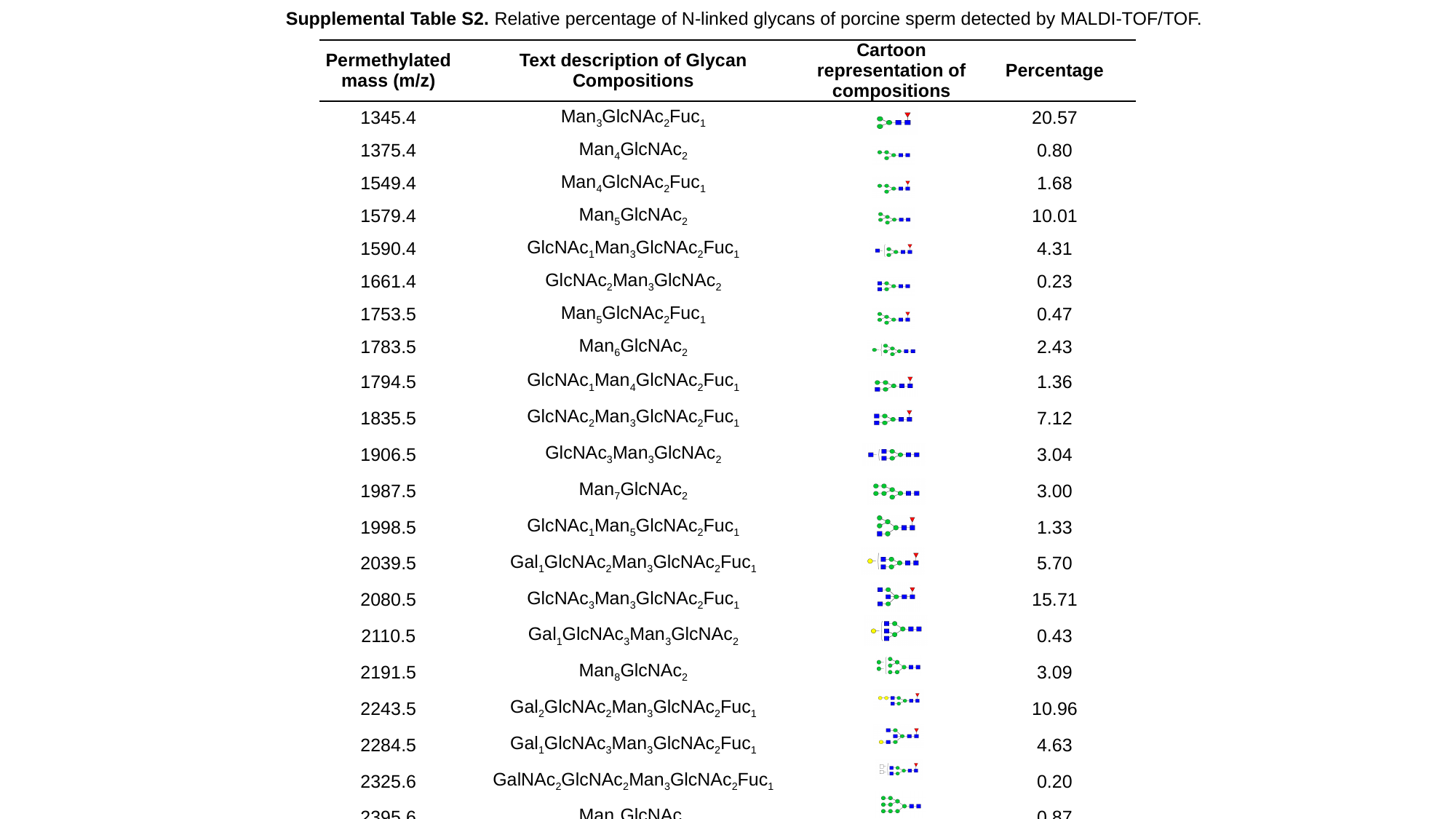

Supplemental Table S2. Relative percentage of N-linked glycans of porcine sperm detected by MALDI-TOF/TOF.
| Permethylated mass (m/z) | Text description of Glycan Compositions | Cartoon representation of compositions | Percentage |
| --- | --- | --- | --- |
| 1345.4 | Man_3_GlcNAc_2_Fuc_1_ | | 20.57 |
| 1375.4 | Man_4_GlcNAc_2_ | | 0.80 |
| 1549.4 | Man_4_GlcNAc_2_Fuc_1_ | | 1.68 |
| 1579.4 | Man_5_GlcNAc_2_ | | 10.01 |
| 1590.4 | GlcNAc_1_Man_3_GlcNAc_2_Fuc_1_ | | 4.31 |
| 1661.4 | GlcNAc_2_Man_3_GlcNAc_2_ | | 0.23 |
| 1753.5 | Man_5_GlcNAc_2_Fuc_1_ | | 0.47 |
| 1783.5 | Man_6_GlcNAc_2_ | | 2.43 |
| 1794.5 | GlcNAc_1_Man_4_GlcNAc_2_Fuc_1_ | | 1.36 |
| 1835.5 | GlcNAc_2_Man_3_GlcNAc_2_Fuc_1_ | | 7.12 |
| 1906.5 | GlcNAc_3_Man_3_GlcNAc_2_ | | 3.04 |
| 1987.5 | Man_7_GlcNAc_2_ | | 3.00 |
| 1998.5 | GlcNAc_1_Man_5_GlcNAc_2_Fuc_1_ | | 1.33 |
| 2039.5 | Gal_1_GlcNAc_2_Man_3_GlcNAc_2_Fuc_1_ | | 5.70 |
| 2080.5 | GlcNAc_3_Man_3_GlcNAc_2_Fuc_1_ | | 15.71 |
| 2110.5 | Gal_1_GlcNAc_3_Man_3_GlcNAc_2_ | | 0.43 |
| 2191.5 | Man_8_GlcNAc_2_ | | 3.09 |
| 2243.5 | Gal_2_GlcNAc_2_Man_3_GlcNAc_2_Fuc_1_ | | 10.96 |
| 2284.5 | Gal_1_GlcNAc_3_Man_3_GlcNAc_2_Fuc_1_ | | 4.63 |
| 2325.6 | GalNAc_2_GlcNAc_2_Man_3_GlcNAc_2_Fuc_1_ | | 0.20 |
| 2395.6 | Man_9_GlcNAc_2_ | | 0.87 |

### Slide 7
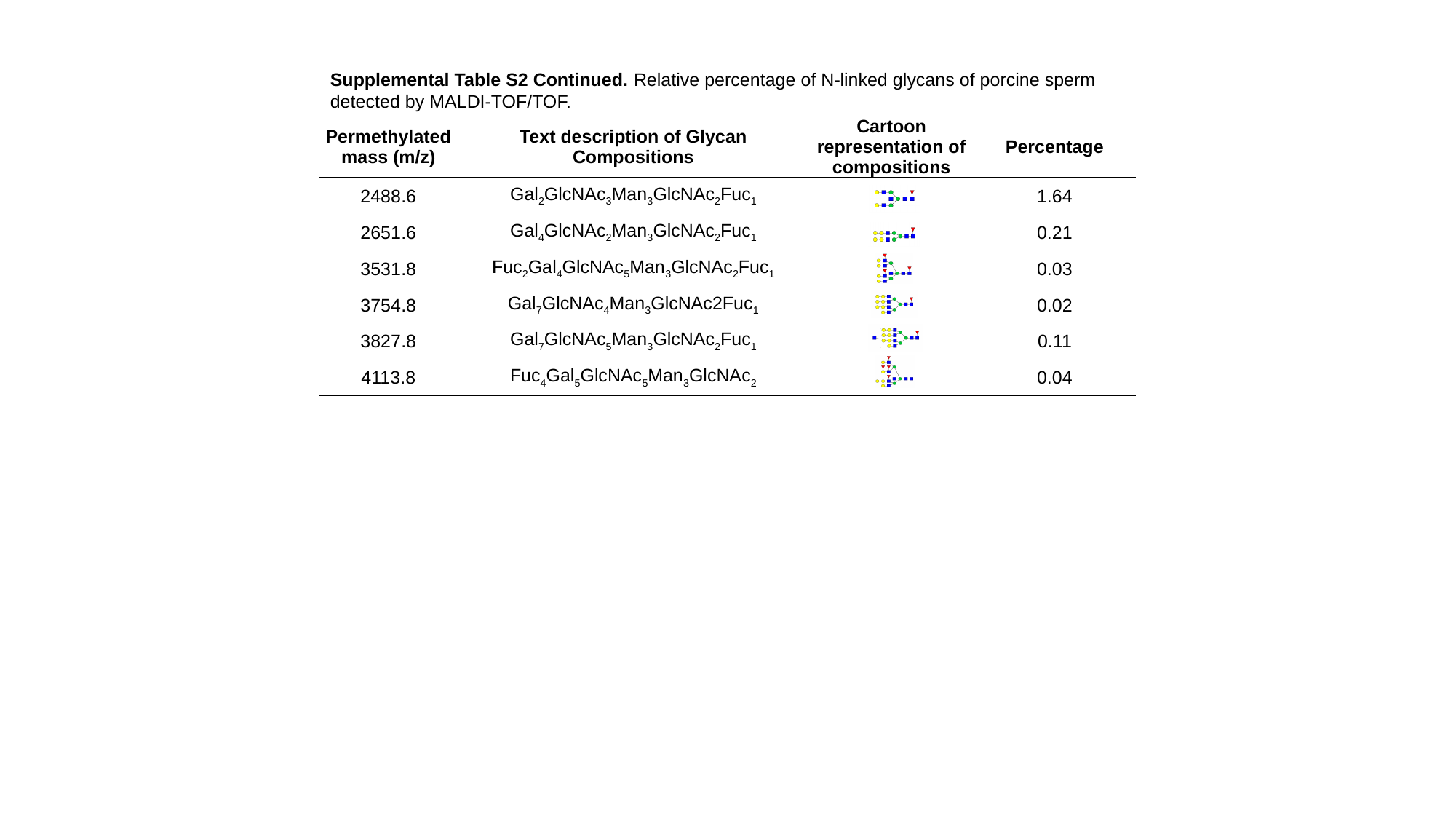

Supplemental Table S2 Continued. Relative percentage of N-linked glycans of porcine sperm detected by MALDI-TOF/TOF.
| Permethylated mass (m/z) | Text description of Glycan Compositions | Cartoon representation of compositions | Percentage |
| --- | --- | --- | --- |
| 2488.6 | Gal_2_GlcNAc_3_Man_3_GlcNAc_2_Fuc_1_ | | 1.64 |
| 2651.6 | Gal_4_GlcNAc_2_Man_3_GlcNAc_2_Fuc_1_ | | 0.21 |
| 3531.8 | Fuc_2_Gal_4_GlcNAc_5_Man_3_GlcNAc_2_Fuc_1_ | | 0.03 |
| 3754.8 | Gal_7_GlcNAc_4_Man_3_GlcNAc2Fuc_1_ | | 0.02 |
| 3827.8 | Gal_7_GlcNAc_5_Man_3_GlcNAc_2_Fuc_1_ | | 0.11 |
| 4113.8 | Fuc_4_Gal_5_GlcNAc_5_Man_3_GlcNAc_2_ | | 0.04 |

### Slide 8
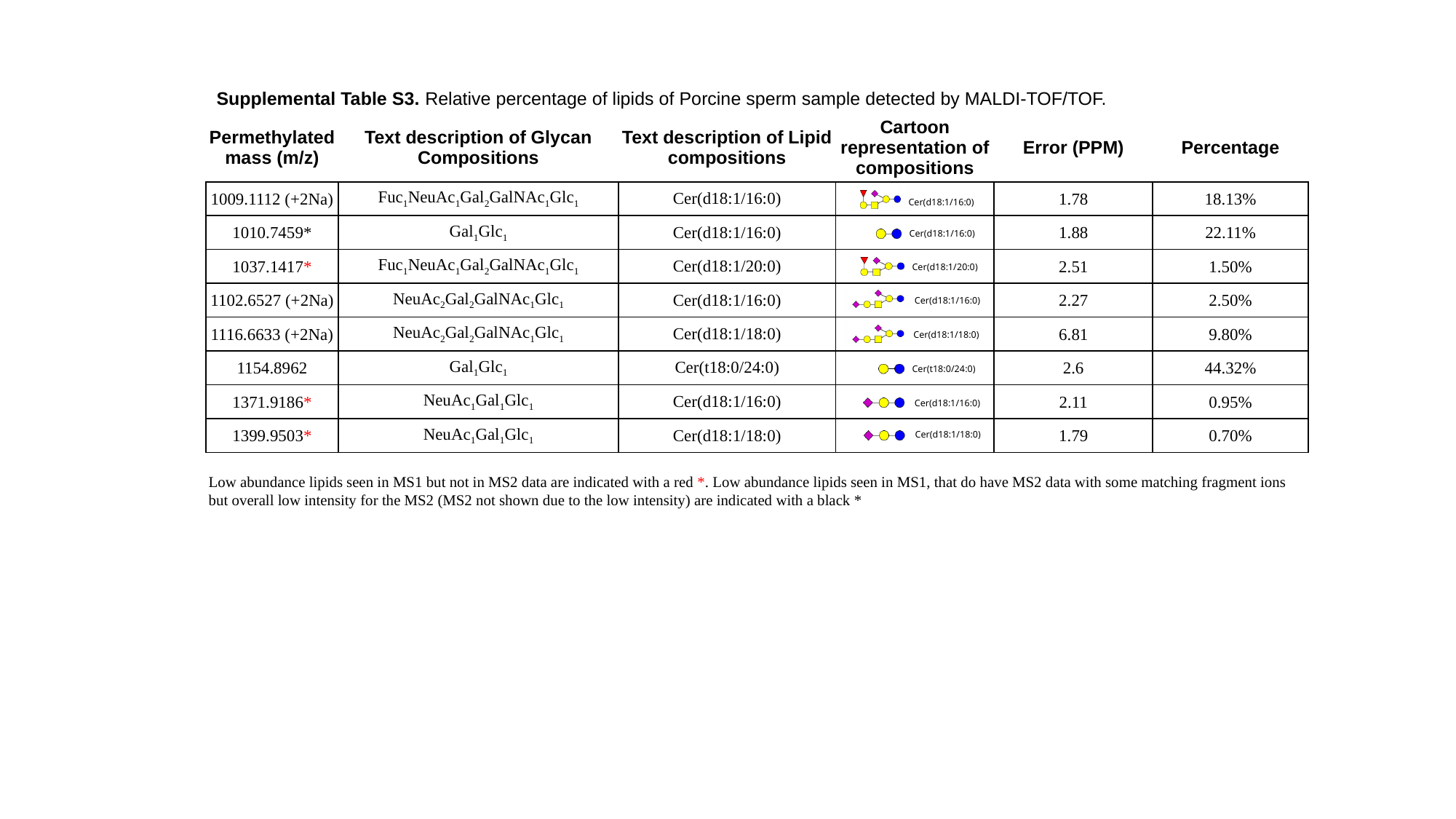

Supplemental Table S3. Relative percentage of lipids of Porcine sperm sample detected by MALDI-TOF/TOF.
| Permethylated mass (m/z) | Text description of Glycan Compositions | Text description of Lipid compositions | Cartoon representation of compositions | Error (PPM) | Percentage |
| --- | --- | --- | --- | --- | --- |
| 1009.1112 (+2Na) | Fuc_1_NeuAc_1_Gal_2_GalNAc_1_Glc_1_ | Cer(d18:1/16:0) | | 1.78 | 18.13% |
| 1010.7459\* | Gal_1_Glc_1_ | Cer(d18:1/16:0) | | 1.88 | 22.11% |
| 1037.1417\* | Fuc_1_NeuAc_1_Gal_2_GalNAc_1_Glc_1_ | Cer(d18:1/20:0) | | 2.51 | 1.50% |
| 1102.6527 (+2Na) | NeuAc_2_Gal_2_GalNAc_1_Glc_1_ | Cer(d18:1/16:0) | | 2.27 | 2.50% |
| 1116.6633 (+2Na) | NeuAc_2_Gal_2_GalNAc_1_Glc_1_ | Cer(d18:1/18:0) | | 6.81 | 9.80% |
| 1154.8962 | Gal_1_Glc_1_ | Cer(t18:0/24:0) | | 2.6 | 44.32% |
| 1371.9186\* | NeuAc_1_Gal_1_Glc_1_ | Cer(d18:1/16:0) | | 2.11 | 0.95% |
| 1399.9503\* | NeuAc_1_Gal_1_Glc_1_ | Cer(d18:1/18:0) | | 1.79 | 0.70% |
Cer(d18:1/16:0)
Cer(d18:1/20:0)
Cer(d18:1/16:0)
Cer(d18:1/16:0)
Cer(d18:1/18:0)
Cer(t18:0/24:0)
Cer(d18:1/16:0)
Cer(d18:1/18:0)
Low abundance lipids seen in MS1 but not in MS2 data are indicated with a red *. Low abundance lipids seen in MS1, that do have MS2 data with some matching fragment ions but overall low intensity for the MS2 (MS2 not shown due to the low intensity) are indicated with a black *

### Slide 9
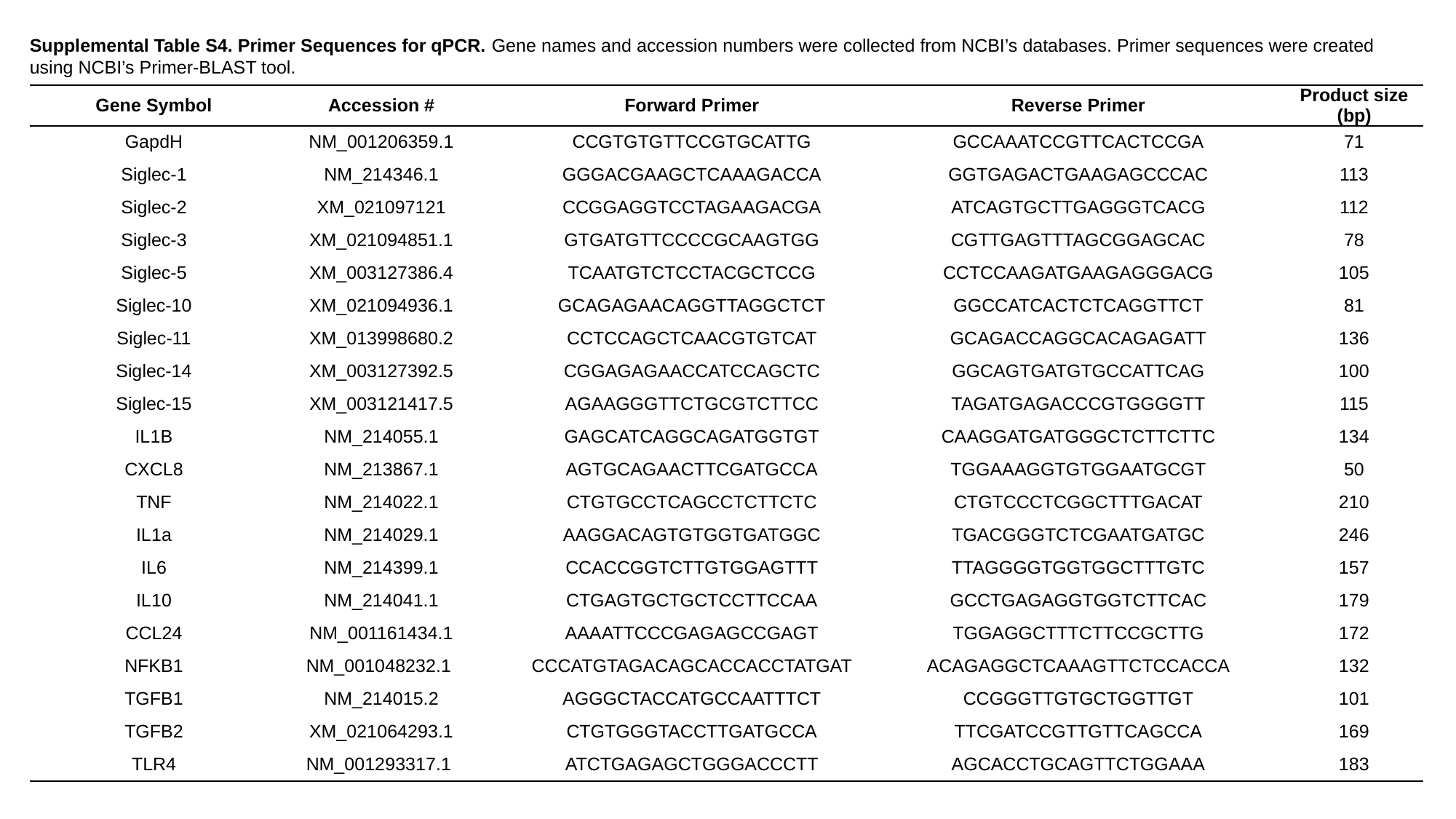

Supplemental Table S4. Primer Sequences for qPCR. Gene names and accession numbers were collected from NCBI’s databases. Primer sequences were created using NCBI’s Primer-BLAST tool.
| Gene Symbol | Accession # | Forward Primer | Reverse Primer | Product size (bp) |
| --- | --- | --- | --- | --- |
| GapdH | NM\_001206359.1 | CCGTGTGTTCCGTGCATTG | GCCAAATCCGTTCACTCCGA | 71 |
| Siglec-1 | NM\_214346.1 | GGGACGAAGCTCAAAGACCA | GGTGAGACTGAAGAGCCCAC | 113 |
| Siglec-2 | XM\_021097121 | CCGGAGGTCCTAGAAGACGA | ATCAGTGCTTGAGGGTCACG | 112 |
| Siglec-3 | XM\_021094851.1 | GTGATGTTCCCCGCAAGTGG | CGTTGAGTTTAGCGGAGCAC | 78 |
| Siglec-5 | XM\_003127386.4 | TCAATGTCTCCTACGCTCCG | CCTCCAAGATGAAGAGGGACG | 105 |
| Siglec-10 | XM\_021094936.1 | GCAGAGAACAGGTTAGGCTCT | GGCCATCACTCTCAGGTTCT | 81 |
| Siglec-11 | XM\_013998680.2 | CCTCCAGCTCAACGTGTCAT | GCAGACCAGGCACAGAGATT | 136 |
| Siglec-14 | XM\_003127392.5 | CGGAGAGAACCATCCAGCTC | GGCAGTGATGTGCCATTCAG | 100 |
| Siglec-15 | XM\_003121417.5 | AGAAGGGTTCTGCGTCTTCC | TAGATGAGACCCGTGGGGTT | 115 |
| IL1B | NM\_214055.1 | GAGCATCAGGCAGATGGTGT | CAAGGATGATGGGCTCTTCTTC | 134 |
| CXCL8 | NM\_213867.1 | AGTGCAGAACTTCGATGCCA | TGGAAAGGTGTGGAATGCGT | 50 |
| TNF | NM\_214022.1 | CTGTGCCTCAGCCTCTTCTC | CTGTCCCTCGGCTTTGACAT | 210 |
| IL1a | NM\_214029.1 | AAGGACAGTGTGGTGATGGC | TGACGGGTCTCGAATGATGC | 246 |
| IL6 | NM\_214399.1 | CCACCGGTCTTGTGGAGTTT | TTAGGGGTGGTGGCTTTGTC | 157 |
| IL10 | NM\_214041.1 | CTGAGTGCTGCTCCTTCCAA | GCCTGAGAGGTGGTCTTCAC | 179 |
| CCL24 | NM\_001161434.1 | AAAATTCCCGAGAGCCGAGT | TGGAGGCTTTCTTCCGCTTG | 172 |
| NFKB1 | NM\_001048232.1 | CCCATGTAGACAGCACCACCTATGAT | ACAGAGGCTCAAAGTTCTCCACCA | 132 |
| TGFB1 | NM\_214015.2 | AGGGCTACCATGCCAATTTCT | CCGGGTTGTGCTGGTTGT | 101 |
| TGFB2 | XM\_021064293.1 | CTGTGGGTACCTTGATGCCA | TTCGATCCGTTGTTCAGCCA | 169 |
| TLR4 | NM\_001293317.1 | ATCTGAGAGCTGGGACCCTT | AGCACCTGCAGTTCTGGAAA | 183 |

### Slide 10
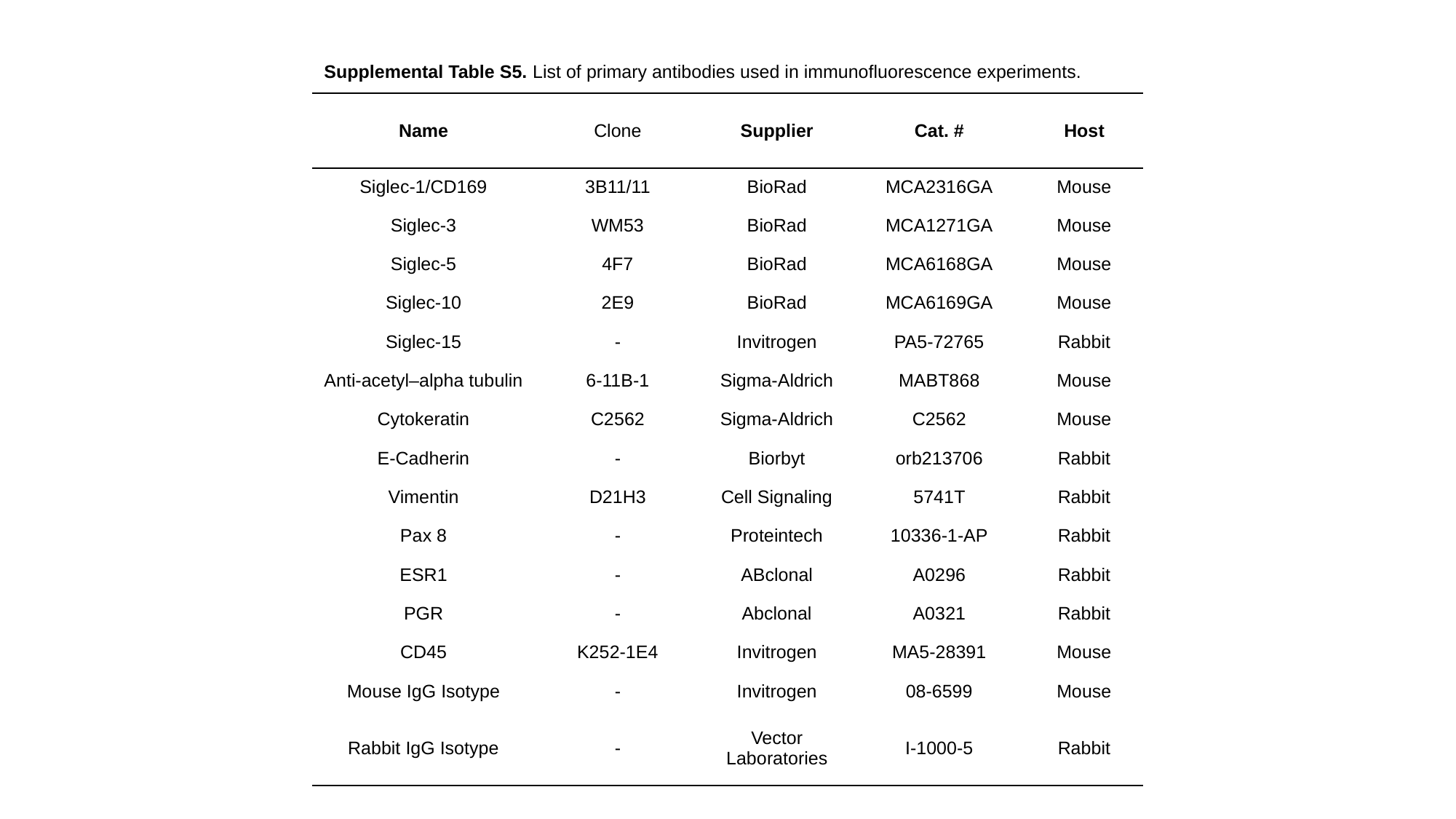

Supplemental Table S5. List of primary antibodies used in immunofluorescence experiments.
| Name | Clone | Supplier | Cat. # | Host |
| --- | --- | --- | --- | --- |
| Siglec-1/CD169 | 3B11/11 | BioRad | MCA2316GA | Mouse |
| Siglec-3 | WM53 | BioRad | MCA1271GA | Mouse |
| Siglec-5 | 4F7 | BioRad | MCA6168GA | Mouse |
| Siglec-10 | 2E9 | BioRad | MCA6169GA | Mouse |
| Siglec-15 | - | Invitrogen | PA5-72765 | Rabbit |
| Anti-acetyl–alpha tubulin | 6-11B-1 | Sigma-Aldrich | MABT868 | Mouse |
| Cytokeratin | C2562 | Sigma-Aldrich | C2562 | Mouse |
| E-Cadherin | - | Biorbyt | orb213706 | Rabbit |
| Vimentin | D21H3 | Cell Signaling | 5741T | Rabbit |
| Pax 8 | - | Proteintech | 10336-1-AP | Rabbit |
| ESR1 | - | ABclonal | A0296 | Rabbit |
| PGR | - | Abclonal | A0321 | Rabbit |
| CD45 | K252-1E4 | Invitrogen | MA5-28391 | Mouse |
| Mouse IgG Isotype | - | Invitrogen | 08-6599 | Mouse |
| Rabbit IgG Isotype | - | Vector Laboratories | I-1000-5 | Rabbit |
